# Complete HINTW arrays reveal lineage-associated structural haplotypes on the chicken W chromosome

**DOI:** 10.64898/2026.12.07.772139

**Authors:** Hanshin D. Shin, Heebal Kim

## Abstract

Ampliconic arrays on sex-limited chromosomes mutate rapidly, and whether their structure is inherited along maternal lineages is unknown. We combined a telomere-to-telomere chicken W with long reads from 41 females, complete HINTW arrays assembled from 11 HiFi females (nine W haplotypes) and short reads from 227 females. The single-copy W is collinear in 14 whole-W assemblies and resolves three maternal lineages that split about 90,000–230,000 years ago. Complete arrays of the crown-W1 subclade, which dominates commercial lines, share an expanded distal A block and carry about 11 more A and 3 fewer B units than other haplotypes, whereas a deep-W1 array resembles those of W2 and W3. Within-study short-read and ovary-transcript comparisons likewise show a higher A/B ratio in crown-W1 females. Unit-level sequence identity is conserved within subclades but largely lost between lineages, a pattern that, among the models tested in forward simulations, only those including gene conversion reproduce.

## Introduction

Sex-limited chromosomes stop recombining and lose most of their genes^1^, yet their ampliconic regions are among the most dynamic parts of the genome. Tandem and palindromic repeats evolve by unequal exchange and gene conversion, which alter copy number and spread variants among copies^2-4^. On the human Y, gene conversion homogenises palindrome arms^5^ and non-allelic homologous recombination causes recurrent deletions and duplications^6^,^7^, whereas mouse Y ampliconic genes have expanded to hundreds of copies^8^. Complete assemblies of 43 human Y chromosomes revealed extensive structural variation among haplogroups^9^, and although selection appears to maintain ancestral amplicon copy numbers^10^, copy-number variation is partly structured by haplogroup^11^. If array structure is inherited, lineages should carry distinct configurations that change by rare, discrete mutations; if it is rebuilt recurrently, similar configurations should arise independently. Distinguishing these views requires accurate measurement of each array, which ampliconic sequence resists.

In birds, females are heterogametic and the W chromosome is female-limited. The W has degenerated to different extents across bird lineages^12^, but in most it retains a few dosage-sensitive regulators under purifying selection^13^,^14^ and several multicopy gene families whose copy numbers differ among species^15^. Variation of the W within species, and of its ampliconic regions in particular, has remained largely inaccessible because most reference genomes lacked the W and population studies relied on short reads. Chicken pangenomes have catalogued structural variation across breeds^16^, and complete chicken assemblies that include the W have only recently appeared^17-19^.

HINTW (also called Wpkci or ASW), the most amplified W gene, is a W-specific paralogue of HINT1 expressed female-specifically in early embryos and gonads^20^,^21^. Long proposed as a female determinant, it does not change gonadal fate when overexpressed^22^, and its role in female differentiation is still debated^23^. Sequence comparisons indicate gene conversion among its copies^24^, the gene shows signatures of adaptive evolution^25^, and it is a common target for the molecular sexing of chicken embryos^26^. In the telomere-to-telomere (T2T) W, HINTW forms a single tandem array of 54 units of about 5.6 kb in five subfamilies (Fig. 1), but how this array varies within the species, and whether its structure follows maternal lineages, is unknown.

**Fig. 1.**
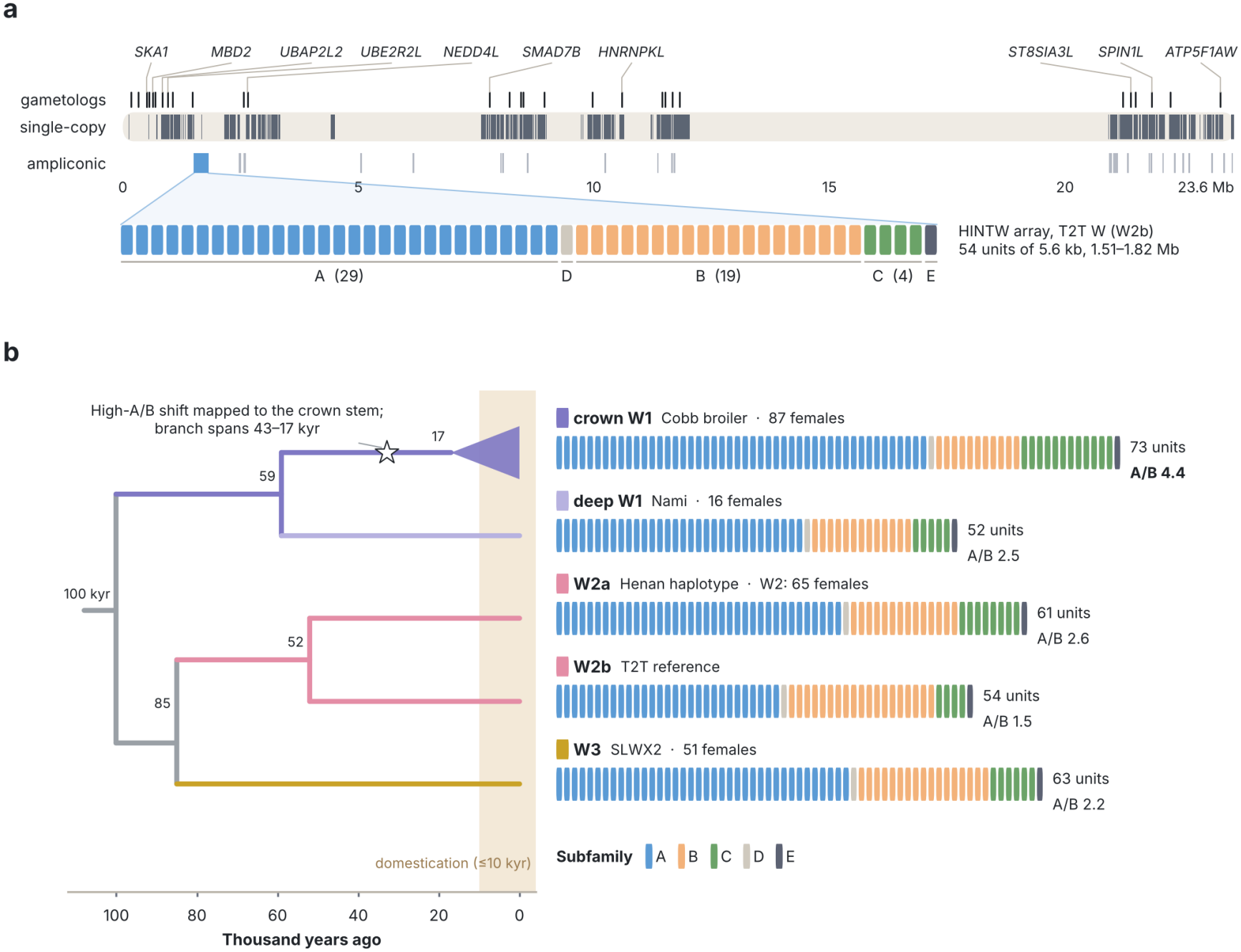
A conserved W backbone carries lineage-associated HINTW array configurations. **a**, The T2T W chromosome (OZ376343.1, 23.6 Mb; lineage W2b). Ticks above, the 30 single-copy gametologs (named genes labelled); backbone, the callable single-copy W (4.93 Mb after the male-mismapping mask); below, ampliconic families, with HINTW in blue. The zoom shows the T2T HINTW array: 54 units of about 5.6 kb in the subfamily order A–D–B–C–E. **b**, Schematic time-scaled tree of the maternal W lineages, with one complete assembled HINTW array per lineage (crown W1, Cobb broiler; deep W1, Nami; W2a, a T2T-project female carrying the Henan haplotype; W2b, the T2T reference; W3, SLWX2). Node ages are in thousand years under the interspecific split calibration (crown-W1 nodes as in Supplementary Fig. 6c); rate-based calibrations give older ages. The star on the crown stem marks the low-to-high A/B transition placed there by stochastic maps; because this branch spans about 43– 17 kyr (outer 95% bounds 53–12 kyr), the star denotes an inferred change in A/B state within that window rather than a dated structural event. Shading marks domestication (≤10 kyr); female numbers are short-read females of each lineage in the W tree (219 in total).

Measurement is the main obstacle. Ampliconic copy number is usually inferred from read depth, which is sensitive to library preparation and sequencing batch, and assemblies of near-identical tandem repeats often collapse^27^,^28^. A test of lineage structure therefore needs population-scale data analysed with batch-aware models, together with complete, depth-checked array assemblies. Chickens offer both, with thousands of public genomes that include females and HiFi reads for many breeds. Because the W is co-inherited with the mitochondrial genome, W lineages are maternal lineages, and because chickens were domesticated from red junglefowl, with gene flow from other *Gallus* species^29^,^30^, within the last few thousand years^31^, their W chromosomes record both wild and domestic maternal history.

To our knowledge, HINTW has not been compared among maternal lineages with batch-aware models or resolved unit by unit in complete arrays. Here we combine the T2T W with long reads from 41 females, complete HINTW array and whole-W assemblies from HiFi data, and short-read genomes of 227 females (Fig. 1). We show that the callable single-copy W is a conserved, collinear backbone carried by three deep maternal lineages, and that crown-W1 arrays share a high-A/B block configuration whose history is consistent with a single origin, possibly before domestication. Unit order and sequence are conserved within subclades, whereas between lineages unit-level similarity erodes in a way best explained by gene conversion. Depth from single long-read libraries and public assemblies both depart substantially from complete-array counts, so absolute counts are best taken from complete assemblies that pass a self-depth check.

## Results

### Three deep maternal W lineages share a conserved single-copy backbone

We screened public short-read genomes of about 470 *Gallus* BioSamples and retained 227 females that passed quality control, namely 211 *G. gallus* (164 domestic and 47 wild), 15 females of three other *Gallus* species and one of unassigned species (Fig. 1; Supplementary Data 1). Because metadata sex labels were unreliable, sex was called from W and Z read depth. Reads were mapped to the T2T W (OZ376343.1, 23.59 Mb)^19^, a mask built from 73 males reduced the callable single-copy W from 5.75 to 4.93 Mb, and haploid joint calling yielded 79,102 biallelic SNPs, 10,249 of them polymorphic within *G. gallus*.

Among 219 low-missingness females (209 QC-passed *G. gallus* females and 10 KLC females from PRJNA884895), the single-copy W resolves three deep *G. gallus* lineages, W1 (n=103), W2 (n=65) and W3 (n=51) (Figs. 1b and 2a), each monophyletic with 100% ultrafast-bootstrap support; W2 and W3 are sister lineages. Divergence is 2.3–2.7×10^-4^ per bp between lineages and 0.8–1.4×10^-4^ within them. Calibrated with a 2.6–3.0-Myr split from *G. lafayettii*^30^, the deepest *G. gallus* W split is about 90–110 kyr old (88–226 kyr under mutation-rate-based calibrations; Supplementary Fig. 1), so domestic chickens carry maternal lineages far older than domestication^29^,^31^.

**Fig. 2.**
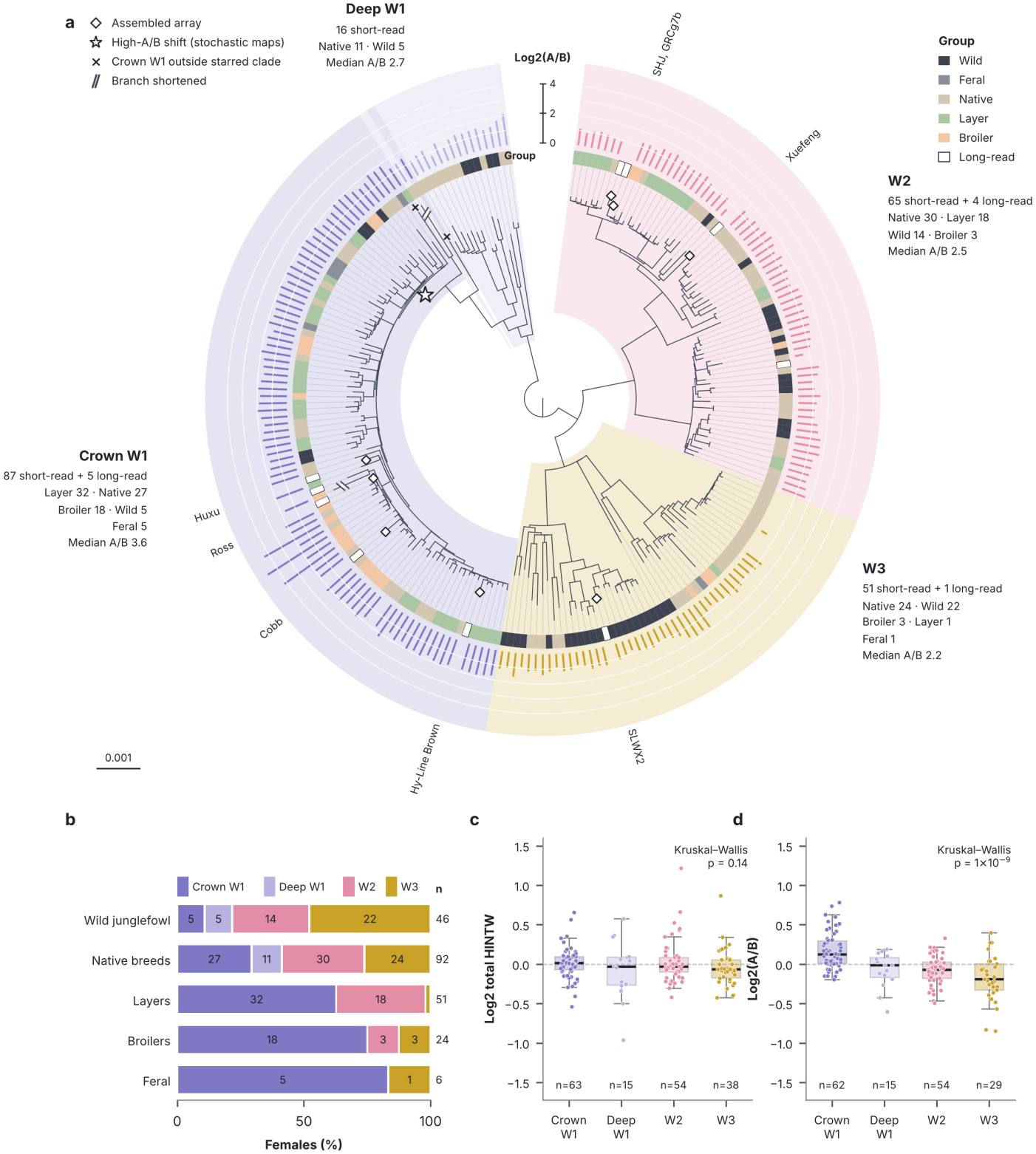
Three maternal W lineages differ in distribution and in HINTW composition. **a**, Maximum-likelihood W tree of 229 *G. gallus* females, 219 from short reads and 10 from long reads (IQ-TREE, 78,262 variable sites, 1,000 ultrafast bootstraps; rooted with *G. varius*, not shown; scale bar, substitutions per site; two terminal branches longer than 0.005 are shortened at break marks). W1, W2 and W3 each have 100% support, and W2 and W3 are sisters. Shaded sectors give each female’s lineage as used throughout: deep W1, the 16 W1 females more than 0.6% of variable sites from the commercial W1 haplotype; crown W1, all other W1 females. Text beside each sector gives numbers of females, groups and median A/B. The star marks the stem of the clade to which stochastic maps assign the low-to-high A/B transition (Supplementary Fig. 6e); it holds the 81 crown-W1 females used for mapping and dating plus three B-deletion carriers, one female without A/B and five long-read birds, and two further crown-W1 females lie just outside it (crosses; membership in Supplementary Data 1). Diamonds, assembled-array birds in the tree (Nami, the Henan-haplotype T2T-project female and the game fowl are not in the tree). Inner ring, group (open boxes, long-read birds); outer bars, short-read log2(A/B) (scale at top; no values for long-read birds, whose depth is library-biased; the three values above 4 are B-deletion carriers). **b**, Share of each lineage among the 219 short-read *G. gallus* females by group (numbers in bars, females; n, group totals). **c**, **d**, Total HINTW copy number (**c**) and log2(A/B) (**d**) from short reads, centred on the BioProject mean (BioProjects with at least two females; B-deletion carriers excluded), by lineage (boxes, median and interquartile range; whiskers, 1.5 times the interquartile range; points, females; n below each box). After centring, total copy number shows no significant lineage difference (Kruskal–Wallis p=0.14; effect sizes in the text), whereas crown W1 retains a higher A/B ratio (p=1×10^-9^).

The lineages are unevenly distributed. W1 dominates commercial lines (18 of 24 broilers and 32 of 51 layers), whereas wild red junglefowl mostly carry W3 (22 of 46) or W2 (14 of 46) (Fig. 2b). The Cobb and Ross broilers and the Korean Yeonsan Ogye share a near-identical W1 haplotype, and the T2T reference W belongs to a W2 subclade (W2b) that is 839–961 single-copy SNPs from all assembled W2a birds. Four of six *G. sonneratii* females (five after QC) carry a *G. gallus*-type W, indicating captive hybrids.

The single-copy W is conserved in sequence and structure. Its 26 single-copy gene models are under purifying selection (πN/πS 0.15 in wild and 0.10 in domestic birds; dN/dS against *G. lafayettii* 0.147), and the only two stop-gain variants are singletons (Supplementary Fig. 2). No callable 10-kb bin is missing in more than 12% of short-read females, and whole-W assemblies of 14 HiFi females (Supplementary Fig. 3) recover 98.7–99.4% of the callable single-copy W with 0–2 candidate breakpoints each, none shared between birds. We therefore found no large structural polymorphism, although smaller or repeat-embedded variants would escape these tests.

The whole-W assemblies also give a common scale of W divergence. Over the 4.93 Mb, birds assigned to one haplotype differ by 24–92 SNPs, which may include assembly error, and we group birds within 100 SNPs into one haplotype. Distinct haplotypes within a subclade differ by 161–344 SNPs, deep W1 (defined below) differs from crown W1 by 982–1,048, and the three lineages differ by 1,350–1,792.

### HINTW composition differs among lineages and is concentrated in the crown-W1 subclade

In the T2T W, HINTW forms one tandem array (1.505–1.815 Mb) of 54 units of about 5.6 kb. Adjacent units differ at a median of 0.2% of aligned positions (0.5% when indels are counted), and clustering at 2% divergence defines five subfamilies in the order A (29 units)–D (1)–B (19)–C (4)–E (1).

In short reads, total HINTW copy number varies about twofold (5th–95th percentiles, 47–92 copies), but BioProject explains about 45% of its variance. After centring on BioProject, total copy number shows no detectable phylogenetic signal (Pagel’s λ≈0, p=1) and no significant lineage difference (Kruskal–Wallis p=0.14; Fig. 2c). Within BioProjects, totals in W2, W3 and deep W1 differ from crown W1 by 0.00 (95% CI −0.13 to 0.13), −0.11 (−0.26 to 0.03) and −0.15 (−0.36 to 0.06) log2 units, so differences of about 20% cannot be excluded; a mixed model that also draws on contrasts between BioProjects gives lower totals in W3 and deep W1 (−0.18 and −0.19; p=0.003 and 0.04), but those contrasts are confounded with batch. Subfamily composition behaves differently. The A/B ratio differs among lineages (median 3.5 in W1, 2.5 in W2 and 2.2 in W3; Kruskal–Wallis p=1×10^-25^, or 1×10^-9^ after centring; Fig. 2d) and carries moderate phylogenetic signal (Pagel’s λ=0.565, p=9×10^-27^). Mixed models with a BioProject random effect and instrument and PCR covariates give lower log2(A/B) in W2 (−0.57) and W3 (−0.68) than in W1 (both p<0.001), with BioProject explaining only 7% of the variance. The effect holds within wild birds, is reproduced by diagnostic 31-mer counts (Spearman ρ=0.95 with depth-based A/B) and appears within a single Cobb flock sequenced in one batch, in which W1 females without the deletion described below carry about 53 A and 12.5 B copies and W2 females about 36 A and 15 B copies. Within BioProjects, the difference in log(A/B) between two females increases with their W divergence (ρ=0.50, within-project permutation p=0.002; Supplementary Fig. 4).

To test this pattern in complete arrays, we assembled the HINTW array with its flanks from HiFi reads of 11 females carrying nine W haplotypes (Fig. 3a; Table 1). They comprise four crown-W1 birds (the Cobb and Ross broilers, which share the commercial haplotype, a Hy-Line Brown layer and a bird of the Chinese Huxu breed), one deep-W1 bird (Nami), five W2a birds (a T2T-project female carrying the Henan haplotype, SHJ and the GRCg7b broiler, which share a haplotype, Xuefeng and a game fowl) and one W3 bird (SLWX2). Every array lies in one contig spanning both flanks, and reads mapped back to their own assembly cover every array base, with array/flank depth of 0.81–1.24 and 0–6 units per array at ≥1.5 times the array-median depth (Supplementary Fig. 5b). Exact counts may still be off by these few units. Raw HiFi reads mapped without baiting gave similar array/flank depths (0.90 for Cobb and 0.89 for SHJ), so baiting did not mask a collapse. Public assemblies of other birds of the same breed agree in subfamily counts for Nami and the game fowl, whereas a public Silkie W with only 23 units is probably collapsed (Fig. 3a).

**Fig. 3.**
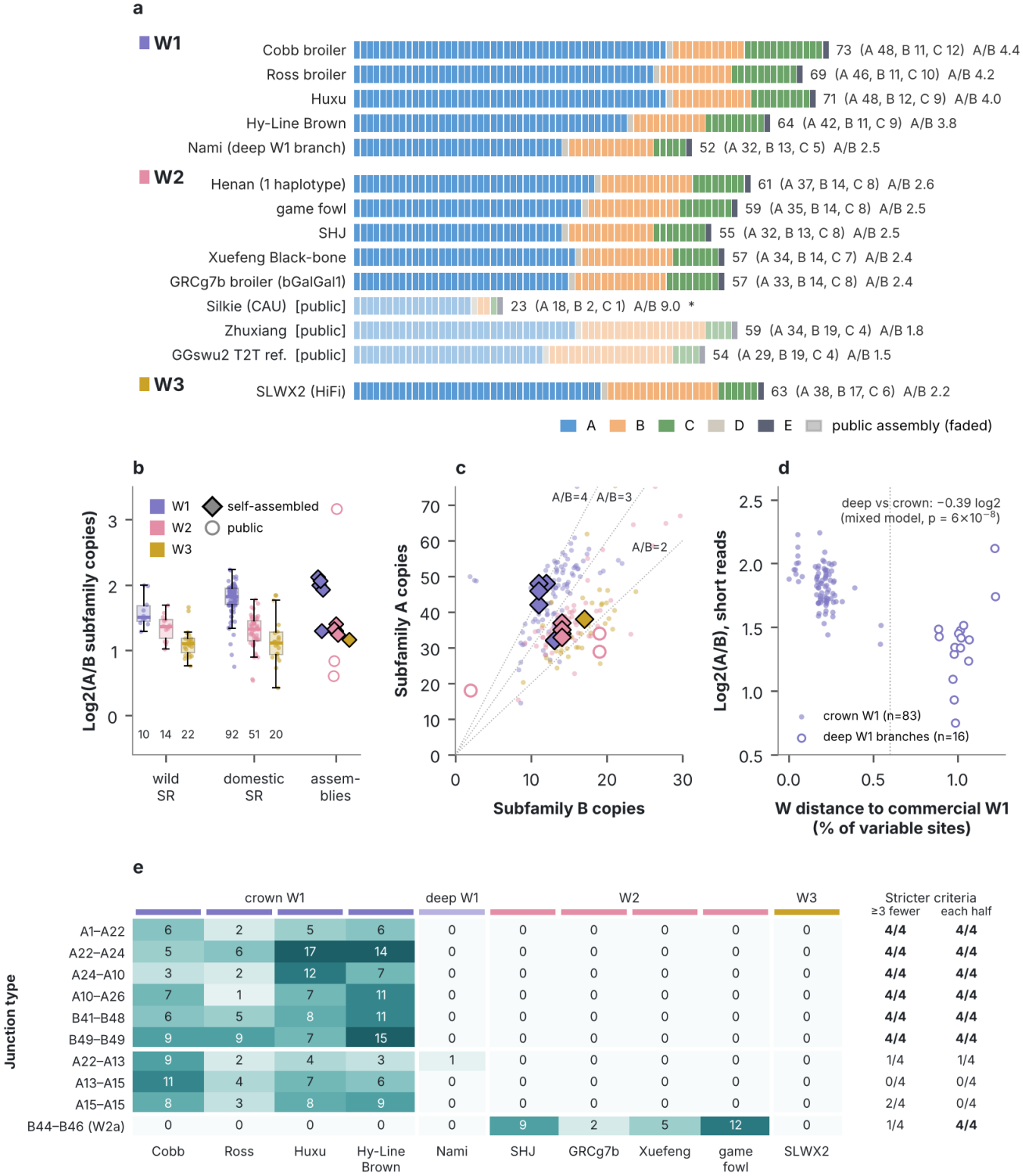
Complete HINTW array assemblies localise the composition effect to crown W1. **a**, Complete HINTW arrays, each one contig spanning both flanks, with units in T2T orientation coloured by subfamily and grouped by W lineage. Self-assembled arrays come from 11 HiFi females carrying nine W haplotypes; public complete arrays are faded, and an asterisk marks a likely collapsed or incomplete public array. Nami is deep W1. **b**, log2(A/B) by lineage in wild and domestic short-read females (boxes, median and interquartile range; n below) and in assemblies (diamonds, self-assembled; open circles, public). **c**, Subfamily A against B copies; dots, short-read females; large markers, assemblies; dotted lines, A/B = 2, 3 and 4. **d**, Within W1 (short reads; Cobb-flock B-deletion carriers excluded), log2(A/B) against W distance to the commercial W1 haplotype. Deep-W1 females (n=16) have lower A/B than crown W1 (n=83): −0.39, mixed model with BioProject random effect, p≈6×10^-8^. Assembled crown-W1 and other haplotypes do not overlap (3 versus 6 haplotypes; exact two-sided Mann–Whitney p=0.024, the minimum possible; descriptive). **e**, Raw HiFi reads of ten birds, mapped without baiting, assigned to junction types when all 723 adjacent-unit junctions of the 12 complete arrays compete (default criterion: ≥99.7% identity and at least one fewer difference than any window of another type). Rows, the nine crown-W1-specific types and the W2a-specific type; columns, birds grouped by lineage (colour bar above). Right, the number of owner birds (crown W1, or W2a for the last row; of four) still supported under two stricter criteria: at least three fewer differences, or at least one fewer in each 3-kb half. The upper six crown types remain supported in all four crown-W1 birds; A22–A13, A13–A15 and A15–A15 are sensitive to the criterion. If a type were present in all six non-crown birds, 2.6–5.7 reads would be expected in each, and the probability of observing no more reads than seen is ≤3×10^-8^ per type; this joint probability does not establish absence in any single bird.

**Table 1.** Composition of complete HINTW array assemblies.

| W group | Birds (haplotypes) | A units | B units | C units | Total units | A/B |
|---|---|---|---|---|---|---|
| Crown W1 | 4 (3) | 42–48 | 11–12 | 9–12 | 64–73 | 3.8–4.4 |
| Deep W1 (Nami) | 1 (1) | 32 | 13 | 5 | 52 | 2.5 |
| W2a | 5 (4) | 32–37 | 13–14 | 7–8 | 55–61 | 2.4–2.6 |
| W3 (SLWX2) | 1 (1) | 38 | 17 | 6 | 63 | 2.2 |

Crown-W1 arrays carry on average about 11 more A units and 3 fewer B units than the other haplotypes, with no overlap in A, B, C, total units or log2(A/B) (Table 1; Fig. 3b, c). With three crown-W1 and six other haplotypes, complete separation gives the smallest attainable exact two-sided Mann–Whitney p (0.024); because this grouping was chosen after a planned W1-versus-non-W1 comparison, we treat it as descriptive and rely on the concordant short-read evidence below. After a conservative collapse correction, A counts (44–49 versus 32–41) and A/B (3.4–4.0 versus 2.2–2.9) remain separated, whereas B counts overlap (11–14 versus 13–17). W1 as a whole separates only B (p=0.016) and log2(A/B) (permutation p=0.024), because the deep-W1 Nami array falls with those of W2 and W3.

Short reads give concordant evidence within W1 (Fig. 3d). Of 99 W1 females, 16 differ from the commercial W1 haplotype at more than 0.6% of variable sites and fall on deep, early-diverging branches (Fig. 2a). These deep-W1 females include Lijiang, Nixi, Zhenyuan, Gongbujiangda, Aseel and Onagadori chickens and wild *G. g. murghi*, *G. g. jabouillei* and *G. g. bankiva*. Their median log2(A/B) is 1.41, against 1.84 in crown W1 (mixed model −0.39, p≈6×10^-8^), and A/B declines with distance from the commercial haplotype (ρ=−0.55). In all ten BioProjects that include crown-W1 females and females of other lineages, crown-W1 females have the higher median log2(A/B) (by 0.25–1.02; fixed-effects model +0.55, SE 0.05), and in the two BioProjects with both crown- and deep-W1 females, deep-W1 females are lower by 0.53 (p=0.02; Supplementary Fig. 6a). Reference mapping does not create this contrast. Libraries simulated from the 12 complete arrays recovered log2(A/B) within −0.10 to +0.08 and a crown-W1 excess of 0.63–0.73 (0.72 in the assemblies), and correcting for simulated lineage biases raises the BioProject effect to +0.62 (Supplementary Fig. 7a, b). Because deep W1, W2 and W3 share the lower ratio, the high-A/B configuration is most parsimoniously a derived state of crown W1.

A Brownian-motion reconstruction cannot place the shift, because the 95% interval for the W1 ancestor (log2 A/B 1.04–1.95) includes the crown-W1 median. With A/B coded as two states, stochastic character mapping (100 maps) placed a low-to-high transition on the stem of an 81-female clade in every map at thresholds of 1.6, 1.7 and 1.8 and in 52 maps at 1.5. This clade holds 81 of the 83 crown-W1 females with short-read A/B, including all 77 with log2(A/B) >1.6; the other two fall just outside it (crosses in Fig. 2a). At a threshold of 1.4, close to the deep-W1 and W2 medians, the high state is instead inherited from an older ancestor (Supplementary Fig. 6e). A phylogenetic regression on crown membership is not significant (Pagel’s λ=0.92; effect 0.21, SE 0.22, p=0.36), as expected when the effect rests on one shift on one branch.

Raw HiFi reads, mapped without baiting and assigned competitively among all 723 junctions of the 12 complete arrays, support all nine crown-specific junction types in every crown-W1 bird (1–17 reads) and, apart from one Nami read, in none of the six other birds (Fig. 3e). If a type were present in all six, 2.6–5.7 reads would be expected in each, so observing no more reads than we did has a probability of ≤3×10^-8^ per type; this joint test does not exclude a type from any single bird. Six types (A1–A22, A22–A24, A24–A10, A10–A26, B41–B48 and B49–B49) remain supported in all four crown-W1 birds, and in no other bird, under two stricter assignment criteria, whereas A22–A13, A13–A15 and A15–A15 depend on the criterion. The W2a-specific junction is supported only in W2a birds. In short reads, the depth signature of the distal A22–A24 expansion is elevated in crown-W1 females of every group, including five wild red junglefowl (p=0.0009) and the quarter most distant from the commercial haplotype (p=1×10^-4^), and it does not decline with that distance (ρ=0.09; Supplementary Fig. 6b). These observations are consistent with a single origin of the configuration on the crown stem but do not establish it, because the inferred transition depends on how the ratio is coded and later changes in individual units cannot be excluded.

The configuration may predate domestication. It is carried by 93% of crown-W1 females (log2 A/B >1.6, against 12% of deep-W1 females) and by all four crown-W1 assemblies, including that of the Chinese Huxu breed. Node ages from inter-group distances on the ML tree place the crown-W1 common ancestor at about 17 kyr (95% interval 12–23 kyr), the start of the crown stem at about 43 kyr (35–53 kyr) and the crown–deep W1 split at about 59 kyr (50–70 kyr) under the interspecific calibration; rate-based calibrations give older and wider intervals (Supplementary Fig. 6c). Simulated reference bias changes these ages by less than 2%, and bins in which *G. lafayettii* maps at normal depth give 14, 41 and 55 kyr (Supplementary Fig. 7h). If the high-A/B state arose on the crown stem, it arose within a window of about 43–17 kyr (outer 95% bounds 53–12 kyr) that may predate domestication within roughly the last 10 kyr^29^,^31^. Consistent with this, crown W1 also occurs in 26 native-breed females and in five wild or captive red junglefowl, all inside the crown clade (Fig. 2a).

### Read depth and public assemblies depart from complete-array counts

Complete assemblies allow depth-based copy numbers to be compared with assembly-based counts (Fig. 4a, b). Short-read depth was within 8% of the assembled count in four of five birds (median absolute difference 5%; 8% for A/B), whereas the GRCg7b library deviated by −28% and short reads from the mother of the Huxu bird, which shares its W haplotype, by −22%. Single PCR-free long-read libraries deviated more, by a median of 19% from the bird’s own assembly (11 birds; range −24% to +51%; 23% for A/B) and by +5%, −56% and −62% for three Henan-haplotype birds compared with the haplotype’s complete 61-unit array (triangles in Fig. 4a, b).

**Fig. 4.**
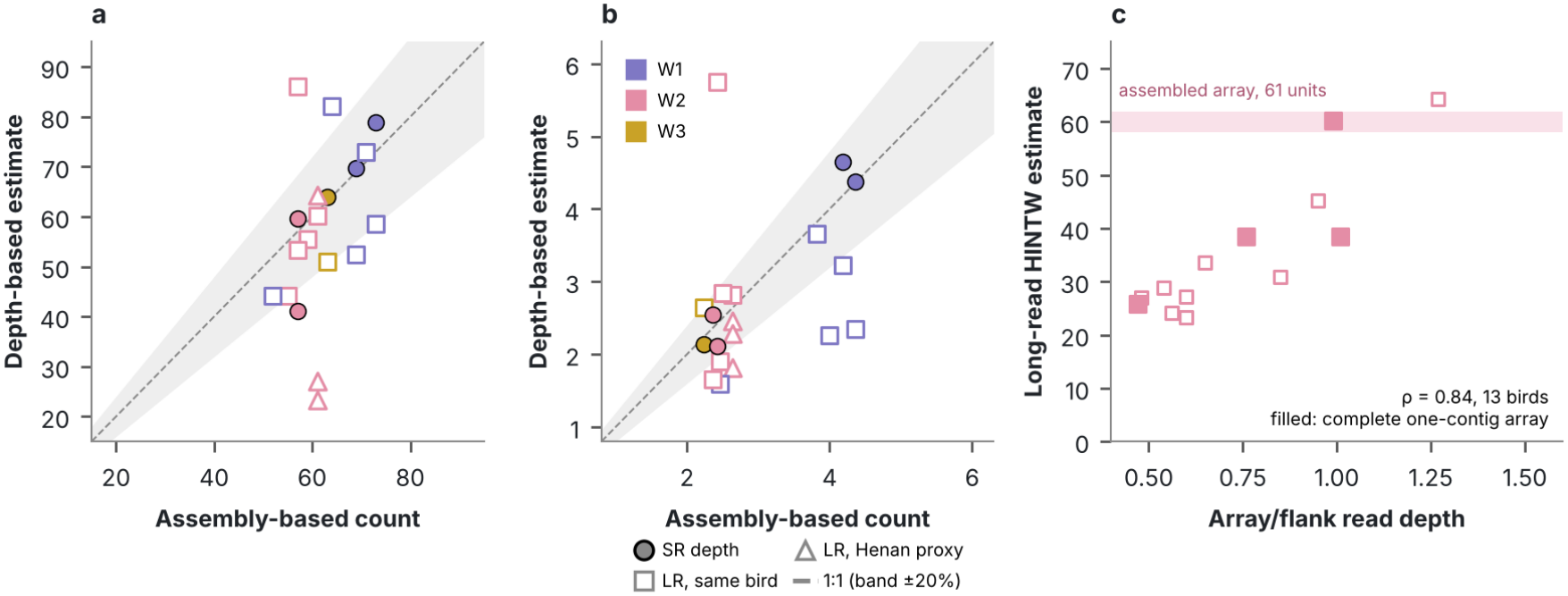
Depth-based copy number against assembly-based counts. **a**, **b**, Total HINTW units (**a**) and A/B (**b**) estimated from read depth against assembly-based counts. Filled circles, short reads against the same individual’s assembly; open squares, PCR-free long reads against the same individual’s assembly; open triangles, three Henan-haplotype birds with fragmented assemblies against the haplotype’s complete 61-unit array; colour, lineage; grey band, ±20%. The median absolute difference from the assembly-based count is 5% for short reads (n=5; one library −28%) and 19% for long reads against the same bird (n=11; −24% to +51%); the three Henan proxies differ by +5%, −56% and −62%. **c**, Thirteen HiFi females sharing one W2a haplotype (Henan): long-read depth estimate of HINTW copies against the array/flank depth of each bird’s reads on its own assembly (Spearman ρ=0.84, p=0.0003; both axes contain array read depth, so the correlation is descriptive). Filled squares, complete one-contig arrays; band, the assembled array (61 units, identical in the two complete, collapse-free assemblies).

Thirteen HiFi females that share one W2a haplotype (12 from one Henan population and the T2T-project female) show where the long-read deviation comes from (Fig. 4c). Their two complete single-contig arrays are identical (61 units; A37, B14, C8), and lower totals (51–60 units) come from fragmented or locally collapsed contigs. Long-read depth estimates nevertheless range from 23 to 64 copies (coefficient of variation 0.37), whereas single-copy W/Z depth varies little (0.71–0.89; coefficient of variation 0.07). The estimates track each library’s array/flank depth on its own assembly (Spearman ρ=0.84, p=0.0003), a descriptive relation because both quantities contain array depth, so single-library depth cannot be read as copy number.

Public assemblies of the same individuals dropped or collapsed units in all four comparisons (Fig. 3a; Supplementary Fig. 5a), giving 31 rather than 48 A units in the Huxu T2T assembly, 44 rather than 48 in Cobb, 8 rather than 14 B units in Xuefeng, and 12 rather than 57 units before a gap in the GRCg7b reference W. Absolute counts are therefore best taken from complete assemblies that pass a self-depth check.

### On short timescales, arrays change by discrete block gains and losses

Birds that share a W haplotype carry nearly the same array. The Cobb and Ross arrays (66 single-copy SNPs apart) have 73 and 69 units and differ by two A and two C units, the SHJ and GRCg7b arrays (44 SNPs apart) have 55 and 57 units and differ by one A and one B unit, and the two complete Henan-haplotype arrays are identical. In the first two pairs, 96% and 98% of aligned unit pairs differ by less than 0.1%. Some differences coincide with elevated per-unit depth (Supplementary Fig. 5b) and may partly reflect local collapse, so they are upper bounds. Over the shortest timescales we can sample, arrays therefore change little and in whole units.

One commercial flock carries a larger, putative deletion that is still segregating (Fig. 5a, b). The 14 Cobb females of BioProject PRJNA597842 were sequenced together and carry W1 (n=7) or W2 (n=7), and five of the seven W1 females, but none of the W2 females, show a near-complete loss of B-subfamily depth. In these carriers B falls from 12.5 to 2.4 copies, C from 7.2 to 4.3 and A from 53.1 to 49.9, a loss of about 16 depth-estimated units (about 90 kb; total HINTW 77 to 59). No read pairs or split reads join the retained D30 unit to the distal C units, as expected if the breakpoints lie within near-identical units, so we treat the event as a putative B-subarray deletion; simulated B losses place the carriers’ relative B/A of about 0.2 at a loss of most of the B subarray (Supplementary Fig. 7d). Carriers and non-carriers share the commercial W1 haplotype, so the putative deletion arose on that haplotype. None of 636 commercial crossbred broilers genotyped by restriction-digest sequencing met the carrier criterion (relative B/A ≥0.65 in every bird; Fig. 5c), but losses of up to a third of the B units would escape this threshold, so we report no detected carriers rather than a frequency bound.

**Fig. 5.**
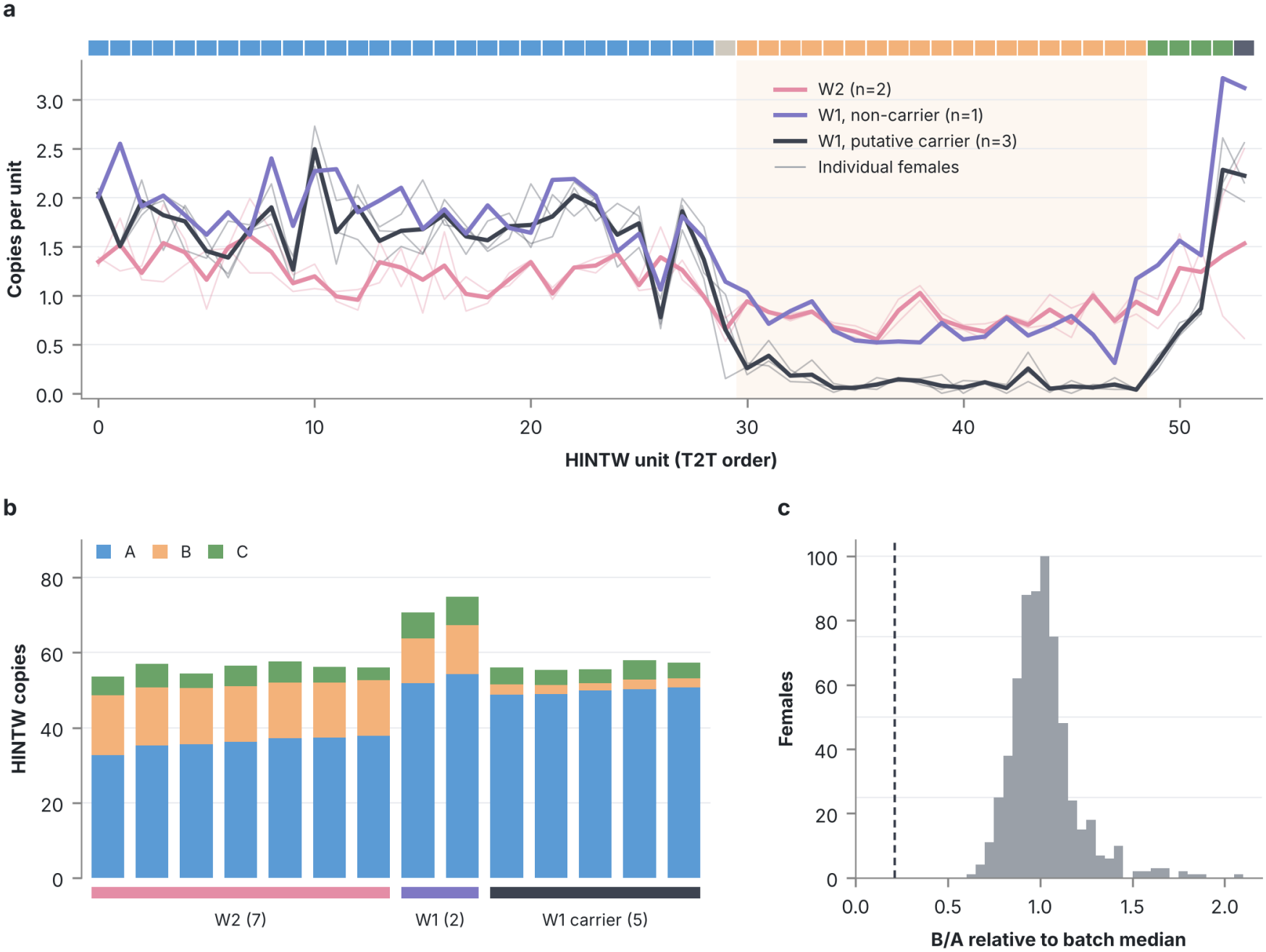
A putative B-subarray deletion in one commercial flock. **a**, Short-read copy number per HINTW unit (T2T order; subfamily bar above) in six Cobb females of one flock (PRJNA597842): W2 (pink, n=2), W1 non-carrier (purple, n=1) and W1 carriers of the putative B-subarray deletion (dark grey, n=3); thick lines, group means; thin lines, individual females. The shaded band marks subarray B. **b**, Subfamily copies of all 14 females of the flock, grouped by W lineage and carrier status (bar below). B-subfamily depth is lost in 5 of 7 W1 and 0 of 7 W2 females; in carriers B falls from 12.5 to 2.4 copies, and A, B and C together by about 16 depth-estimated units (about 90 kb; total HINTW 77 to 59). No read pairs or split reads join the retained D unit to the distal C units, so the junction is unresolved. **c**, Within-batch relative B/A in 636 commercial crossbred broilers (restriction-digest GBS, PRJNA682423). No bird met the carrier criterion (expected relative B/A about 0.2, dashed line).

### Unit order and sequence are conserved within subclades and diverge between lineages

To follow array structure across lineages, we compared all 681 units of the 11 complete arrays and the 54 T2T units and aligned the arrays unit by unit (Fig. 6). Within a subclade, arrays align collinearly and matched units differ by a median of 0.02%, about 1 bp per unit (Fig. 6a, b). The share of aligned units differing by <0.1%, which we call unit-level sequence conservation, is 96–98% within a haplotype, 71– 95% within crown W1 and 54–76% within W2a. Because recent paralogues also meet this threshold, the measure describes conserved unit order and sequence rather than the descent of individual copies. Arrays of one subclade differ by discrete block insertions or deletions; Cobb, for example, carries extra proximal A1/A2 and C53 copies relative to Ross and Hy-Line Brown.

**Fig. 6.**
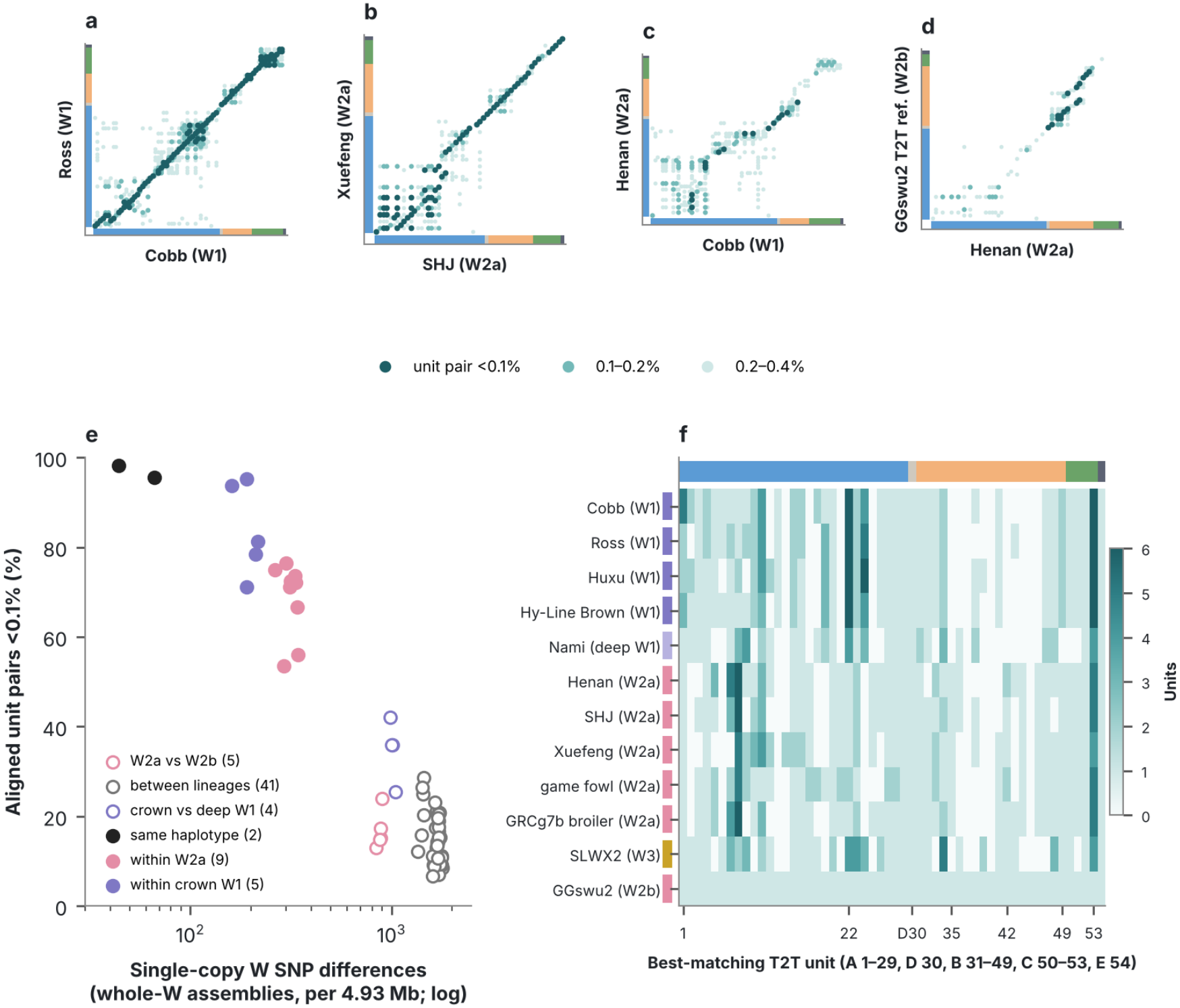
HINTW unit order and sequence are conserved within W subclades and diverge between them. **a–d**, Unit-level dot plots between complete arrays. Each dot is a pair of units with edit divergence <0.1% (dark), 0.1–0.2% or 0.2–0.4% (light); subfamily bars on the axes; the share of aligned unit pairs that differ by <0.1% is 96% (a), 72% (b), 9% (c) and 24% (d). **a**, Cobb versus Ross (crown W1, same haplotype). **b**, SHJ versus Xuefeng (W2a). **c**, Cobb versus Henan (W1 versus W2). **d**, Henan versus the T2T array (W2a versus W2b). **e**, Share of aligned unit pairs differing by <0.1% against single-copy W SNP differences between whole-W assemblies (log scale; 12 arrays, 66 pairs; Spearman ρ=−0.72; Mantel permutation p=0.0002; robust to threshold, gap cost and counting each haplotype once, Supplementary Fig. 6d). **f**, Unit-type content of each array: the number of units best matching each T2T unit (colour scale), showing the crown-W1 distal A22–A24 expansion, the W2a proximal A7/A8 expansion and C53 copies expanded in all arrays.

Between subclades, unit-level conservation is largely lost (Fig. 6c, d). Only 7–29% of aligned units differ by <0.1% between lineages, and W2a and W2b share only 13–24%, about as few as W1 and W2. Conservation is lowest in the A and C subarrays (between lineages, 10% of aligned A, 24% of B and 5% of C units, against 71%, 87% and 92% within subclades). Across the 66 pairs of 12 arrays, conservation declines with single-copy W divergence (Spearman ρ=−0.72; Mantel permutation p=0.0002; Fig. 6e), and the decline is robust to the threshold, the gap cost and counting each haplotype once (ρ=−0.46 to −0.76, all p≤0.004; Supplementary Fig. 6d).

Forward simulations show which of the tested processes can produce this decay (Supplementary Fig. 8a–d). When each pair is evolved from one of its arrays by the observed single-copy divergence, point mutation leaves 99% of units conserved between lineages (observed, 14%), an eightfold higher rate matches the number of differences but leaves no conserved units, and block duplication and deletion change composition but leave 74% of units conserved. Adding gene conversion between nearby units (2-kb tracts) reproduces all five statistics between lineages (conserved units 0.14 versus 0.14 observed; mosaic units 0.22 versus 0.18) as well as conservation within subclades. The ranking holds when pairs or whole arrays are resampled and when each haplotype group is held out (Supplementary Fig. 8e, f), so gene conversion together with block gains and losses is the best-supported of the tested explanations, although its rate is only loosely constrained.

This loss is not an alignment artefact. Regardless of position, only 8–36% of units have a counterpart within 0.1% in another lineage, against 71–92% within subclades, and the best match differs by a median of 0.20%, eight times the single-copy W divergence (Supplementary Data 3). Nor are the arrays homogenised, because neighbouring units differ by a median of 0.52% and for 68% of units the closest unit in another lineage is closer than the closest paralogue. HiFi reads show short (<1 kb) patches of foreign-subfamily sequence inside units, typical of gene conversion, at 9–25 per Mb of array sequence.

The crown-W1 composition reflects a shared block configuration (Fig. 6f) that raw HiFi reads confirm independently of the assemblies (Fig. 3e; Supplementary Fig. 6f). All four crown-W1 arrays carry an expanded distal A block in which units best matching T2T units A22–A24 recur eight to nine times, and they share a B region that lacks the B35, B36 and B42–B46 unit types; W2a arrays instead carry a proximal A7/A8 expansion. Short reads replicate the distal A excess in 206 females, in whom the share of A-subfamily depth at T2T units 22–24 is higher in crown W1 than in deep W1, W2 and W3 (median 0.113 versus 0.099–0.108; Mann–Whitney p=2×10^-11^). In simulations this depth share tracks the A22–A24-type content of an array, compressed about tenfold, so the population difference is as large as the assemblies predict; it reports unit content (also high in the W3 SLWX2 array) rather than block order (Supplementary Fig. 7c).

The deep-W1 Nami array lies between these states. Its single-copy W is 982–1,048 SNPs from crown W1 and 1,596–1,716 from W2 and W3, and it shares 26–42% of units with crown-W1 arrays and 7–20% with W2 arrays. It carries part of the W1 signature, a threefold A22 block and B38 and B47/B48 units, but lacks the eightfold A22–A24 expansion. All 11 complete arrays retain the canonical A–D–B–C–E order of subfamily blocks, so they differ in the number and types of units within blocks rather than in block order.

To ask whether the composition difference is reflected in transcripts, we screened 92 public RNA-seq runs from 12 BioProjects (Supplementary Data 1). Twenty-six libraries lacked HINTW expression and were treated as putative males (Supplementary Fig. 9a), and W SNPs in the transcripts assigned 64 female libraries to a lineage (32 crown W1, 26 W2 and 6 W3). In ovary and gonad libraries from the four studies that include both groups, crown-W1 females had a higher ratio of A- to B-subfamily HINTW reads than W2 and W3 females (30 libraries; +0.58 log2 units, SE 0.20, p=0.008; within-project permutation p=0.001; Supplementary Fig. 9b, c), whereas HINTW expression level did not differ (p=0.69). After accounting for classification bias, the difference is consistent with copy number, although the interval is wide (residual −0.28, 95% CI −0.70 to 0.14; Supplementary Fig. 7e, f). Transcript composition also varies among tissues, from 0.34 to 2.23 among six tissues of the Xuefeng bird against 1.69 expected from its array (Supplementary Figs. 7g and 9d). These data therefore show a higher share of A-subfamily transcripts in crown-W1 ovaries, in line with their copy ratio, but not that the configuration alters HINTW protein output.

## Discussion

Complete HINTW arrays reveal a block configuration shared across the crown-W1 maternal subclade, and array order and sequence are more similar within W subclades than between them. The composition difference first seen in population data is therefore real, but it belongs to the crown-W1 configuration rather than to W1 as a whole, and its history is consistent with a single origin that may predate domestication.

The three *G. gallus* W lineages split about 90–230 kyr ago, so the domestic gene pool carries several maternal lineages older than domestication, as do its mitochondrial haplogroups^32^. W1 dominates commercial broilers and layers, and the near-identical crown-W1 haplotype of the Cobb and Ross broilers fits a narrow maternal founder base of broiler lines. The T2T reference W belongs to W2b, a subclade distinct from most W2 birds, so analyses that treat the reference array as the chicken HINTW array start from one of several divergent configurations. The *G. gallus*-type W in captive *G. sonneratii* females is a caution for conservation genomics, because W markers can reveal such maternal introgression.

The single-copy W is under purifying selection and, at the resolution of our tests, structurally uniform. Short reads reveal no large structural polymorphism, and 14 whole-W assemblies recover the callable single-copy W collinearly without shared breakpoints. This fits the view that the remaining W genes are dosage-sensitive regulators^13^,^14^ and makes the single-copy W a clean marker of maternal ancestry against which array evolution can be timed.

Against this backbone, the HINTW array behaves as a lineage-associated structural haplotype. Arrays that share a W haplotype differ by only 0–4 units and aligned units within subclades by about 1 bp, while the putative B-subarray deletion in one Cobb flock suggests that larger steps also occur and can segregate within a line. Three observations are consistent with a single origin of the crown-W1 configuration. Stochastic maps place one low-to-high shift on the crown stem, a branch spanning about 43–17 kyr. All crown-W1 arrays share the crown-specific junctions, six of which are supported in raw reads under every assignment criterion. The distal A signature also occurs in wild and basal crown-W1 females. These observations do not prove a single origin, which may predate domestication, but HiFi data from wild and basal crown-W1 females would test it directly.

Between lineages, unit-level similarity is instead lost. Of the processes we simulated, only gene conversion between nearby units reproduces this loss, as expected if paralogous units within each array continually overwrite one another^2-4^. Gene conversion among HINTW copies had been inferred from sequence variation^24^, and complete arrays suggest that it accumulates independently in each lineage, eroding unit-level similarity between lineages while unit order persists within subclades. Conversion does not homogenise the arrays, however. Neighbouring units remain 0.5% apart, so each array is a mosaic of units of different ages. Because the W has no homologue to recombine with, these exchanges must occur between sister chromatids or within one chromatid, as proposed for the human Y^5^,^6^. The human Y shows the same two levels of change, with largely haplogroup-specific structural haplotypes^9^ and recurrent rearrangements such as the gr/gr deletion^6^,^7^.

Total array size also differs among assembled haplotypes (crown W1, 64–73 units; others, 52–63), but in population data it is dominated by batch effects, and within-study estimates neither detect nor exclude a lineage difference of up to about 20%, so more complete assemblies are needed. Because the high-A/B configuration may predate domestication and also occurs in native breeds and in wild or captive red junglefowl, including two *G. g. bankiva*, founder history explains its prevalence in commercial birds more simply than selection does, although female-specific selection in commercial lines can alter W gene expression^33^. The functional consequence of the configuration is unknown. HINTW overexpression does not change gonadal fate^22^, so the array is unlikely to determine sex, but crown-W1 ovaries carry a higher share of A-subfamily transcripts than W2 and W3 ovaries in the same studies (Supplementary Figs. 7f and 9), so the configuration could shift the protein variants made in the female gonad. HINTW is also a common target for the molecular sexing of embryos^26^. Because lineages differ in subfamily composition and can carry deletions, assays that rely on a fixed HINTW copy number should be validated across maternal lineages or should target single-copy W genes.

Our results also carry a lesson for measurement. Single PCR-free long-read libraries deviated from assembly-based counts by up to 51% in the same bird and produced a 2.8-fold range in 13 birds of one haplotype, although single-copy W depth varied little. Public assemblies dropped or collapsed 4–45 units in every same-bird comparison. Short reads were closer, but batch explains about 45% of the variance in total copy number, and simulations show that short reads recover ratios accurately but compress unit-type differences about tenfold. For population-scale work we therefore recommend composition ratios, within-batch contrasts and k-mer assays, and for absolute array size, complete assemblies that pass a self-depth check.

The study has several limitations. Assembly-based comparisons cover nine W haplotypes, mostly W1 and W2, with one array each for W3 and deep W1, and the haplotype-level test already reaches the smallest p-value that this sample allows. Timing relies on a strict clock for one non-recombining locus, the ancestral-state analysis models the A/B ratio rather than the block structure, and the gene-conversion rate is a model-based, order-of-magnitude estimate. Three of the nine crown-specific junction types depend on the read-assignment criterion, the putative B-subarray deletion lacks a resolved junction, and short reads do not resolve B unit types. Expression data come from public libraries that differ in tissue, age and read length, so they can be compared only within studies and tissues, and without pedigrees we cannot separate germline from somatic change in the arrays. HiFi W assemblies from wild red junglefowl, especially W2 and W3 birds, and from more deep-W1 breeds would sharpen the timing of block configurations, and protein-level data from birds with contrasting arrays would test whether composition affects HINTW function.

## Methods

### Reference and annotation

The female reference combined the T2T assembly GGswu2-m (GCA_977927495.1), including its W (OZ376343.1, 23.59 Mb), with GRCg7b chromosome Z (NC_052572.1) and the mitochondrial genome (NC_053523.1). W genes were annotated by aligning RefSeq chicken W proteins with miniprot 0.18^34^, giving 30 single-copy gametologs and 86 ampliconic loci (HINTW 54; LOC107055434 11; LOC107053122 8; LOC124417063 4; LOC121108216 3; others).

### Public short-read data and processing

Candidate *Gallus* whole-genome runs were identified from NCBI SRA metadata retrieved on 29 October 2026 (21,904 runs from 17,775 BioSamples screened). We selected 368 BioSamples spanning wild junglefowl (*G. gallus* subspecies, *G. sonneratii*, *G. lafayettii*, *G. varius*), native breeds and commercial lines, and added further BioSamples in later rounds (about 470 in total), excluding a museum DNA project (PRJNA879287). Runs were downloaded from the AWS SRA open-data bucket (aria2 1.37.0) and subsampled to about 12 Gb per BioSample (fastq-dump --split-spot -X, sra-tools 3.4.1). Reads carrying any 31-mer from W, Z or mitochondrial sequence were retained with BBDuk (BBMap 40.05; k=31, hdist=0)^35^, mapped with minimap2 2.31 (-ax sr)^36^, and sorted and indexed with SAMtools 1.25^37^. Runs with non-WGS library construction (Hi-C restriction digest, mate-pair or fosmid, oligo-dT) were removed from copy-number estimation; one Hu sample with a mislabelled Hi-C run was re-estimated from its WGS runs only.

Depth was computed with mosdepth 0.3.3^38^ over Z in 100-kb bins (MAPQ≥0), single-copy W gametolog loci (MAPQ≥20), ampliconic loci (MAPQ≥0) and callable W bins (MAPQ≥30). Females were called when single-copy W depth relative to Z (Wsc/Z) exceeded 0.4 and males when it was below 0.05. Female QC required Z/autosome depth 0.4–0.6, Wsc/Z 0.6–1.0 and single-copy W depth ≥2.5×, leaving 227 females. The copy number of each ampliconic family was the summed locus depth divided by the median single-copy W depth.

### Callable W and male-mismapping mask

The callable W comprised 10-kb bins in single-copy W regions with MAPQ≥30 coverage (5.75 Mb). MAPQ≥30 reads from 73 males were used to mask positions covered in ≥7 males and 1-kb bins in which ≥10% of positions were so covered (0.82 Mb), leaving 4.93 Mb.

### Variant calling, lineages and phylogeny

Haploid joint calling over the callable W used BCFtools 1.25^37^ (mpileup -q30 -Q20; call -m --ploidy 1), keeping biallelic SNPs with QUAL≥30 and missingness <0.2 (79,102 SNPs; 266 BAMs). Lineages were defined by UPGMA on pairwise p-distance among the 211 QC-passed *G. gallus* females with missingness <0.3 (209 females) plus 10 KLC females from PRJNA884895 processed the same way (n=219), cut into three clusters; assignments were 100% concordant with and without the male mask. A maximum-likelihood tree was inferred with IQ-TREE 3.1.4^39^ under GTR+ASC on 78,262 variable sites of 246 taxa, including long-read birds, with 1,000 ultrafast bootstraps^40^, and rooted with *G. varius*. Long-read and public-assembly birds were placed by a seven-nearest-neighbour vote on their genotypes at the 79,102 sites.

Phylogenetic signal of log(A/B) and total HINTW was estimated with phytools 2.5.2^41^ (R 4.5.3) as Pagel’s λ^42^ and Blomberg’s K^43^, before and after centring on BioProject. For ancestral states, the ML tree was pruned to the 206 *G. gallus* females with short-read A/B (B-deletion carriers excluded; zero-length branches set to 10^-8^). Continuous log2(A/B) was reconstructed with fastAnc, and for a discrete analysis, females were coded high (log2 A/B >1.6) or low, an all-rates-different Mk model was fitted, and 100 stochastic character maps were drawn with make.simmap; for each map we recorded every branch carrying a low-to-high transition and the females descending from it. A phylogenetic generalised least-squares model (nlme gls with a Pagel correlation structure) regressed log2(A/B) on crown-W1 membership. Stochastic mapping was repeated with high/low thresholds of 1.4–1.8, and trees were handled with ape 5.8.1^44^.

### Lineage age

Per-bp distance was d = N_diff / (L_callable × f_joint), where N_diff is the number of differing genotyped sites, L_callable the callable length (4.93 Mb) and f_joint the fraction of genotyped sites called in both samples. We calibrated it with a 2.6–3.0-Myr split between *G. gallus* and *G. lafayettii*^30^ (the interspecific split calibration), which gives a W mutation rate of 1.3–1.5×10^-9^ per bp per year. As alternatives we used μW = 2μA/(1+α), with autosomal rates μA of 1.5–2.3×10^-9^ per bp per year and male-to-female mutation ratios α of 2–4. Interspecific distances are compressed by reference bias, so this calibration is approximate. De novo SNP calls among HiFi females gave an independent check (between-lineage differences 880–1,610; median 1,318).

### HINTW subfamilies and short-read copy number

The 54 T2T HINTW units (from the start of one HINTW locus to the next, about 5.6 kb) were aligned with MAFFT 7.526 (--auto)^45^. Pairwise divergence on non-gap columns was clustered by UPGMA at 2% (sensitivity 1–3%) into subfamilies A (29 units), D (1), B (19), C (4) and E (1). Subfamily copy number was the summed depth of member loci divided by single-copy W depth. As a complementary assay that does not assign depth to individual units, we counted canonical 31-mers present in ≥90% of the units of one subfamily and absent from all others (A 2,461; B 414) in all reads aligned to the HINTW region; this assay still depends on the initial alignment to the reference.

### Population statistics

Two broiler reference birds labelled wild in BioSample metadata (Cobb SAMN28017485 and Ross SAMN28017486) were recoded as broilers. Linear mixed models (statsmodels 0.15^46^) regressed natural-log A/B, A, B and total HINTW on lineage, domestic status, instrument and PCR use, with a BioProject random intercept; lineage effects are reported converted to log2, and Kruskal–Wallis and Mann–Whitney tests used SciPy 1.18^47^. Within-project tests related pairwise |Δlog(A/B)| to W p-distance by Spearman correlation and permuted trait values within BioProjects (Supplementary Fig. 4). For Fig. 2c, d, log2 total HINTW and log2(A/B) were centred on the BioProject mean in BioProjects with at least two females (21 and 20 BioProjects, 170 and 160 females; B-deletion carriers excluded) and compared among crown W1, deep W1, W2 and W3 by Kruskal–Wallis tests. For total HINTW we also estimated lineage effects relative to crown W1 within BioProjects (log2 total ∼ lineage + BioProject fixed effects) and with a mixed model (BioProject random intercept; instrument and PCR covariates). Both models used the 215 of the 216 non-carrier tree females that have a BioProject accession; the remaining female (SAMD02051127) has none, and including it as its own BioProject leaves the within-BioProject estimates unchanged.

For crown versus deep W1, we computed for each W1 female the p-distance to the commercial W1 haplotype (Yeonsan Ogye, SAMN07713967) over the 79,102 genotyped sites. A gap at 0.6% of variable sites separated a tight crown cluster from 16 divergent females, which we call deep W1. We fitted log2(A/B) ∼ deep + wild + (1 | BioProject) with statsmodels MixedLM, excluding the Cobb-flock B-deletion carriers.

To date the crown-W1 clade, we used the 81-female clade that carries the high-A/B transition on the pruned tree used for stochastic mapping and computed mean per-bp distances (as above) between the two groups separated by its root (77 and 4 females; crown common ancestor), between the clade and its sister group (2 females; start of the stem branch) and between all crown- and deep-W1 females (W1 split). Ages were T = d/(2μW) under the interspecific split calibration (μW 1.3–1.5×10^-9^ per bp per year) and under rate-based calibrations (0.6–1.53×10^-9^). Ninety-five per cent intervals combine 1,000 bootstrap replicates of the 83 100-kb windows of the callable W with the calibration range; these are strict-clock estimates on a single non-recombining locus.

To measure reference bias in these distances, we mutated the T2T W at 1×10^-4^ to 1.6×10^-2^ substitutions per bp, with gamma-distributed rates across 10-kb windows (shape 2) and short indels at 10% of that rate, simulated four 4.6× libraries per level and four from the unmutated W (ART, 150 bp), processed and jointly called them as the population data, and compared d against unmutated libraries with the true divergence in the callable W. We also restricted the callable W to 10-kb bins in which all four *G. lafayettii* females had 0.6–1.5 times, and *G. gallus* females a median of 0.8–1.25 times, their median callable depth (69% of callable bp) and recomputed the calibration and node distances.

To test the crown-W1 block structure in short reads, we used per-unit depth over the 54 T2T units in 206 females, excluding B-deletion carriers. For each female we computed the share of A-subfamily depth at units 22–24, and the analogous shares of B-subfamily depth at B35/36 and B42–46, and compared crown W1 with all other females by Mann–Whitney tests, and compared crown-W1 females by group (wild, native, layer, broiler and feral) and against their distance to the commercial haplotype. For BioProjects that include crown-W1 females and females of other lineages, we computed per-BioProject differences in median log2(A/B) and fitted log2(A/B) ∼ crown + BioProject (fixed effects); for the two BioProjects with crown- and deep-W1 females we fitted log2(A/B) ∼ deep + BioProject and permuted labels within BioProjects (20,000 permutations).

### Coding variation

Twenty-six single-copy W gene models (miniprot rank 1, identity ≥0.95, no frameshift) were analysed. Synonymous and nonsynonymous sites were counted by the Nei–Gojobori method^48^ on callable codons. πN/πS was estimated from 100 random equal-size subsamples (n=47) of wild and of domestic females, and McDonald–Kreitman counts^49^ used *G. lafayettii* as outgroup.

### Long-read data and read-type check

We collected the public PacBio and ONT runs of *Gallus* released in NCBI SRA by 9 November 2026. For copy-number estimation, 66 BioSamples were processed as for short reads, with about 13–30 Gb of input for the first 10 and at most about 15 Gb for the other 56, and mapping presets chosen per run (map-hifi, map-pb or map-ont); after data-based sex calls and removal of five samples with single-copy W depth <2×, 41 females remained (21 HiFi, 15 CLR, 5 ONT). Sex metadata were unreliable: in PRJNA1297950, 12 of 24 chicks labelled female were male, and one Revio sample was a male–female mixture. For assembly we screened 515 PacBio runs: 6,000 reads per run were aligned to OZ376343.1 (minimap2 map-hifi), and runs with a median gap-compressed divergence (de tag; primary alignments, MAPQ 60, >5 kb) ≤1% were treated as HiFi-grade. A repeat search of ENA on 10 November 2026 found no further public HiFi data from female *Gallus*; one run released in 2026 (SAMN62334554, labelled Wuhua Yellow) proved to be a duplicate deposit of the SHJ data and was not counted.

### HINTW array and whole-W assembly

Reads were streamed from local SRA files with fastq-dump in 16 parallel spot-range chunks, each piped into BBDuk (k=31, mkf=0.3) against the whole OZ376343.1 W to give a W-read superset. For the array, reads were re-baited against the HINTW array with about 50 kb of flank on each side (OZ376343.1:1,455,000–1,865,000; k=31, mkf=0.3) and assembled with hifiasm 0.25.0 (-l0)^50^. For the whole W, superset reads with mkf ≥0.5 were assembled the same way.

The 54 T2T units were aligned to contigs with minimap2 (-cx asm20 -N 500 -p 0.2); hits were grouped into unit loci (gap >1.5 kb), and each locus took the subfamily of its best-matching T2T unit. An array was complete when one contig aligned to both the left flank (bait 0–48 kb) and the right flank (362–410 kb). To detect collapse, reads were realigned to their own contigs (minimap2 map-hifi; SAMtools depth), and we compared mean depth over array units with mean depth over the flanks (2–50 kb from the array on each side) and, on the whole-W assembly, with single-copy W depth. Per-unit depth was averaged over each unit’s interior (500 bp trimmed from each end) and normalised to the array median; in a conservative sensitivity analysis, every unit at ≥1.5× counted as two copies. To test whether reference-based baiting biased the assemblies and the self-depth check together, we mapped all raw HiFi reads of ten birds, without baiting (minimap2 -cx map-hifi; fastq-dump in 16 spot-range chunks), to two complete array contigs with their flanks, from the Cobb (crown W1) and SHJ (W2a) assemblies. We kept primary alignments ≥3 kb, computed array and flank (50 kb on each side) depth from alignments with ≥99% identity, and counted reads with ≥99.7% identity spanning each lineage-specific unit junction by ≥3 kb on both sides. Lineage-specific junctions were unit-type adjacencies present in every crown-W1 array (or every W2a array) and in no other complete array.

Whole-W contigs were aligned to OZ376343.1 (minimap2 -cx asm5) to assess coverage and collinearity of the single-copy W. A candidate breakpoint was a pair of consecutive ≥20-kb alignment blocks inside single-copy W with a strand change or an offset >20 kb. Copy numbers of eight ampliconic families (86 T2T loci) were counted by aligning the T2T loci to the contigs (minimap2 -cx asm20 -N 300 -p 0.5), and self-depth was computed in 10-kb windows.

### Single-copy W distances between assemblies

Contigs were aligned (minimap2 -cx asm5 --cs) to the 99 merged single-copy callable segments of OZ376343.1. Positions covered by exactly one alignment (MAPQ ≥20, ≥5 kb) and outside the male mask were kept. Pairwise distance was the number of allele differences over jointly covered positions, scaled to 4.93 Mb. Birds assigned to the Henan haplotype differed by 24–92, which may include assembly error as well as true variation; pairs ≤100 apart were treated as one W haplotype, a practical clustering threshold.

### Public W assemblies

Twenty-five public W sequences from 19 BioSamples were processed in the same way, with units mapped against the whole sequence. An array was complete only if both flanks were present with no gap inside the array. Lineage was assigned by aligning each assembly to OZ376343.1 (minimap2 -cx asm5 --cs), genotyping the 79,102 single-copy sites and taking a seven-nearest-neighbour vote. A public array was flagged as collapsed when short-read depth from the same individual disagreed by >50% for a subfamily, or when it had fewer than 30 units.

### Unit-level comparison of arrays

Every unit of each complete array was extracted in T2T orientation. Edit distances between all pairs were computed with edlib^51^ (global mode) and normalised by mean unit length. Arrays were aligned unit by unit by Needleman–Wunsch, with match cost equal to unit distance and a gap cost of 0.012 per unit. Unit-level sequence conservation was the share of aligned unit pairs that differ by <0.1%; because recent paralogues can also meet this threshold, it measures conserved order and sequence rather than the descent of individual copies. Its relationship with single-copy W distance was tested by a Mantel test^52^ (Spearman; 9,999 permutations of array labels). We repeated the test with thresholds of 0.05% and 0.2%, gap costs of 0.006 and 0.024, and with each pair of same-haplotype arrays (Cobb and Ross; SHJ and GRCg7b) averaged into one haplotype (45 pairs; 4,999 permutations). For unit-type content, each unit was assigned its best-matching T2T unit.

Position-independent matching used the same distance matrix: for every unit we recorded the closest unit anywhere in the other array, and the closest other unit (paralogue) in its own array. Adjacent-unit divergence was computed along each array, as edit distance (including indels) and as the share of mismatches among aligned positions.

### Competitive junction test

Every adjacent-unit junction of the 12 complete arrays (±3 kb, in T2T orientation; 723 windows) was labelled by the T2T unit types of its two units. All raw HiFi reads of the ten birds were streamed without baiting and aligned to the 12 arrays with their flanks (minimap2 -ax map-hifi), and reads with a primary alignment of ≥3 kb were aligned to the window library (minimap2 -cx map-hifi --cs -N 300 -p 0.95). At each junction that a read spans completely, the type of the window with the fewest differences was assigned when identity was ≥99.7% and every window of another type had at least one more difference (three for a stricter count); for two-sided support, each 3-kb half also had to have at least one fewer difference than any window with a different unit type on that side. For each bird, the number of reads expected at a present junction was the median number of reads spanning the windows of its own array at ≥99.7% identity, multiplied by the share of such reads that the competitive rule assigned in crown-W1 birds, and P(0)=e^−λ. The joint probability for a type is the probability, were the type present in every non-owner bird, of observing at most the total number of reads seen in those birds (Poisson with the summed expectation); it does not test absence in individual birds. Types supported in all owner birds under the default and both stricter criteria are reported as robust. Junction types present in a single array served as a negative control, and cross-array support counted reads of each crown-W1 bird spanning the window of each crown-W1 array at ≥99.7% identity.

### Null models for unit conservation

For each of the 66 array pairs, one array (each in turn, two replicates) was evolved into two descendants, each by half the observed single-copy divergence in ten steps. Models were point mutation at the single-copy W rate (P) or at 3–16 times that rate (M); P plus tandem duplication or deletion of blocks (geometric size, mean three units; 2–20 events per array per 3.5×10^-4^ pairwise divergence; PD); and PD with five block events plus gene conversion (10–480 events per array per 3.5×10^-4^; exponential tracts with a mean of 0.5 or 2 kb, or whole units; donor units weighted by exp(−| i−j|/3) or uniform), also combined with two- or fourfold point mutation. For each simulated pair we recomputed, exactly as for the observed arrays, unit-level conservation, the median number of differences between aligned units, the share of aligned units whose partner is also their closest unit, the share of mosaic units and the Bray–Curtis dissimilarity of unit-type counts, and ranked models by the summed root-mean-square deviation over the 66 pairs, with the median number of differences divided by 20 to put it on the scale of the other statistics, which are proportions. To test the ranking, we resampled pairs 1,000 times, resampled the 12 arrays with replacement 1,000 times and scored all pairs of distinct resampled arrays (so that pairs sharing an array are resampled together), chose the best model on the pairs not involving each haplotype group in turn (crown W1, deep W1, W2a, W2b, W3) and scored it on the pairs involving that group, and compared simulations started from either array of a pair (median absolute difference 0.04–0.05 for proportions and about three differences per unit). A unit was mosaic when, at sites where its closest unit in the other array and the best-matching unit for one quarter of it differ, at least three sites on one side of a breakpoint supported one and at least three on the other side supported the other, with at most one discordant site on each side; the statistic was averaged over both arrays of a pair.

### Depth-based estimates against assemblies

For each assembled bird with same-individual short or long reads, we computed per-unit depth over the 54 T2T units divided by single-copy W depth and summed it by subfamily. Same-individual data share the BioSample accession of the assembled bird (Cobb SAMN28017485, Ross SAMN28017486, GRCg7b SAMN15960293, Xuefeng SAMN44850618, SLWX2 SAMN40414255), and their W genotypes were concordant; the Huxu short reads come from its mother (SAMN17573732). Estimates were compared with unit counts of the complete assembly as percentage difference and as A/B; for three Henan-haplotype birds with fragmented assemblies, the haplotype’s complete 61-unit array served as the reference count, and these birds are shown and summarised separately. For the 13 Henan-haplotype birds, the long-read estimate was compared with the array/flank depth of each bird’s reads on its own assembly by Spearman correlation. Because both quantities contain array read depth, this correlation is descriptive; as a control, we compared the spread of the estimates with that of single-copy W/Z depth in the same libraries.

### Simulated short-read libraries

For each complete array and the T2T W, the source genome was the array contig with 50 kb of flank plus the rest of the same bird’s whole-W assembly, from which sequence aligned to the HINTW bait region or to any T2T unit (±2 kb) was removed. ART 2016.06.05 simulated paired-end reads (HiSeq X profile, 150 bp, fragments 350±60 bp; HiSeq 2500 profile, 100 bp, 440±50 bp) at single-copy W depths of 2.5, 4.5 and 9× (population median 4.6×), with three replicates (two at 9×), and with qualities shifted by −8 (-qs, -qs2) to raise the error rate from 0.5% to 2.3%. Mates were interleaved under one name and processed exactly as the population data (BBDuk bait, minimap2 -ax sr, mosdepth over single-copy W and HINTW loci), and A, B, log2(A/B), the A22–A24 depth share and the 31-mer ratio were computed with the population scripts; 31-mers were also counted in all array-derived reads before baiting and mapping, with the same result. The unit count of the assembled array served as truth, and population estimates were corrected by subtracting the mean simulated bias of the female’s lineage at the matching read length, with each haplotype counted once. To measure detection of B loss, 2, 4, 8 or all B units, centred in the B block, were removed from the Cobb and SHJ arrays and simulated at 4.5×. Absolute copy numbers of simulated libraries exceeded the assembled counts by 14–30% for A and B alike in the 11 HiFi arrays (3–7% for the T2T W), so only ratios were compared. Decomposing depth explains this excess: copy number divides array depth (MAPQ≥0) by single-copy W depth (MAPQ≥20), and the MAPQ filter lowers the denominator by 8–17% in simulated and real libraries alike. Real libraries also cover the GC-rich array (53.6% GC, against 46.3% at single-copy loci) 10–19% less per copy than single-copy W, which offsets the filter (estimates 0.97–1.05 of the assembled count in four same-bird libraries), whereas ART reads carry no such bias (Supplementary Data 4).

### Statistics for assembled arrays

Crown W1 was compared with all other haplotypes, and W1 with non-W1, for A, B, C, total units and log2(A/B). We used exact two-sided Mann–Whitney tests and exact permutation tests of the mean difference over all label permutations. Each W haplotype counted once: birds sharing a haplotype (Cobb and Ross; SHJ and GRCg7b) were averaged. For W1 versus non-W1, analyses were repeated with unflagged public complete arrays added and with all complete arrays.

### B-subarray deletion screen

We processed 644 further broiler females with the short-read pipeline: 636 from PRJNA682423 and 8 from the Cobb flock PRJNA597842. B/A was the summed depth of B-subfamily units over A-subfamily units. PRJNA682423 is restriction-digest genotyping-by-sequencing (single-end HiSeq 2500, about 0.4 Gb), so per-unit coverage follows restriction fragments and absolute B/A is not comparable across batches; carriers were therefore called on B/A relative to the batch median. In the Cobb flock (n=14), subfamily copies were compared between carriers (B/A <0.1) and W1 non-carriers, and the W lineage of newly processed females was assigned from W SNP identity at the 79,102 sites (BCFtools, DP≥2). To look for the deletion junction, we counted, in all 14 flock females, read pairs with one mate in T2T units 29– 31 (including the single D unit) and the other in units 48–52, and supplementary alignments linking the same windows (SAMtools; any MAPQ and MAPQ ≥20). Because the sensitivity of the GBS assay for carriers could not be measured, we report the number of birds meeting the carrier criterion rather than a frequency bound.

### HINTW expression

Reads from seven RNA-seq libraries of the assembled Xuefeng bird (PRJNA1188988) were baited against its 57 assembled units (BBDuk, k=25) and aligned with minimap2 (-x splice:sr -N 100 -p 0.99). We kept alignments to the HINTW gene region (unit positions ≤2.6 kb) with ≥100 matching bases and ≥98% identity. Each read was assigned to its best-scoring units, fractionally when tied, and expression was reported per million library reads. Subfamily shares used reads whose best hits all fell in one subfamily.

To compare lineages, we screened 92 public RNA-seq runs from 12 BioProjects (gonad, ovary, pituitary, hypothalamus and testis; Supplementary Data 1). For 39 runs we used the first 15 million spots of the SRA file; for the other 53, we streamed the first 4 million reads of read 1 from ENA. W-derived reads were baited with BBDuk (k=31, mkf=0.5) against OZ376343.1 and aligned with minimap2 (-ax splice:sr) to a copy of the W masked outside the callable single-copy W (±2 kb) and the HINTW array region. W SNPs were genotyped at the 79,102 sites from reads with MAPQ ≥20 and edit distance ≤2. Sites covered by ≥2 reads in any library without HINTW expression (888 sites) were discarded, which removes Z-gametologue reads forced onto the W. A site was called when ≥80% of ≥2 reads carried one allele, and a library took the lineage of the majority of its seven nearest short-read females (≥100 sites, nearest distance ≤1%, ≥5 of 7 votes). HINTW reads were aligned to the 54 T2T units (minimap2 -cx splice:sr -N 100 -p 0.99), filtered as above but requiring 100 matching bases or 90% of the read for 50-bp reads, assigned to subfamilies and counted per million fragments. Libraries with ≥50 HINTW fragments per million were called female, and those without HINTW expression putative males. In ovary and gonad libraries (30 libraries from 30 distinct BioSamples), log2(A/B) of subfamily-diagnostic reads was compared between crown W1 and other lineages with a linear model with BioProject fixed effects in the four BioProjects that contain both (two-sided p from the model and from 100,000 within-project permutations of lineage labels), and with a mixed model with a BioProject random intercept over all such libraries (crown effect 0.57, SE 0.26, p=0.03).

To estimate classification bias, HINTW exons were inferred from spliced alignments of female reads to T2T unit 1 (46–1,330 and 2,162–2,600 bp of the unit), mapped onto every unit of the 12 complete arrays, and single-end reads of 50, 75, 100 and 150 bp were simulated (ART) with equal expression per unit, two replicates each, then baited and classified exactly as above. The expected value of a library was the mean simulated log2(A/B) of the arrays of its lineage at its read length (interpolated), and residuals (observed minus expected) were compared between crown W1 and other lineages with BioProject fixed effects. The seven libraries of the assembled Xuefeng bird were classified the same way.

### Statistics and reproducibility

Biological units were individual birds: 227 short-read females, 41 long-read females, 11 HiFi females with complete arrays (9 W haplotypes) and 64 RNA-seq libraries with a lineage call. Sample sizes were set by the public data available, and exclusions followed the QC criteria above. In haplotype-level tests, birds sharing a W haplotype were counted once, and all tests were two-sided. Batch was handled with BioProject random or fixed effects and with permutations within BioProjects, and exact tests were used for small samples. Simulated libraries had three replicates per setting (two at 9×), each null model was run four times per array pair, and bootstrap intervals used 1,000 replicates. Sample sizes, test statistics and P values are given in the text, figure legends and Supplementary Data 1–4, and the scripts reproduce every analysis from public accessions (Code availability).

## Data availability

All sequencing data analysed here are public in NCBI SRA, ENA and GenBank; BioProject, BioSample and run accessions for every female are listed in Supplementary Data 1. The HINTW array contigs and whole-W assemblies generated in this study (FASTA), HINTW unit coordinates, subfamily assignments and unit sequences, the W SNP genotypes (VCF), the callable-region and male-mask coordinates, the W tree, the junction-test tables and the source data for all figures are deposited in Zenodo (https://doi.org/10.5281/zenodo.24189588). Summary tables are provided as Supplementary Data 1–4.

## Code availability

All analysis scripts (read extraction, assembly, unit annotation, statistics and figures) are archived on Zenodo (https://doi.org/10.5281/zenodo.24189588).

## Acknowledgements

This work was supported by the National Research Foundation of Korea (NRF) grant funded by the Korea government (MSIT) (No. RS-2025-00513118).

## Author contributions

H.D.S. designed the study, performed all analyses and wrote the manuscript. H.K. supervised the project, acquired funding and revised the manuscript.

## Supplementary figures

**Supplementary Fig. 1.**
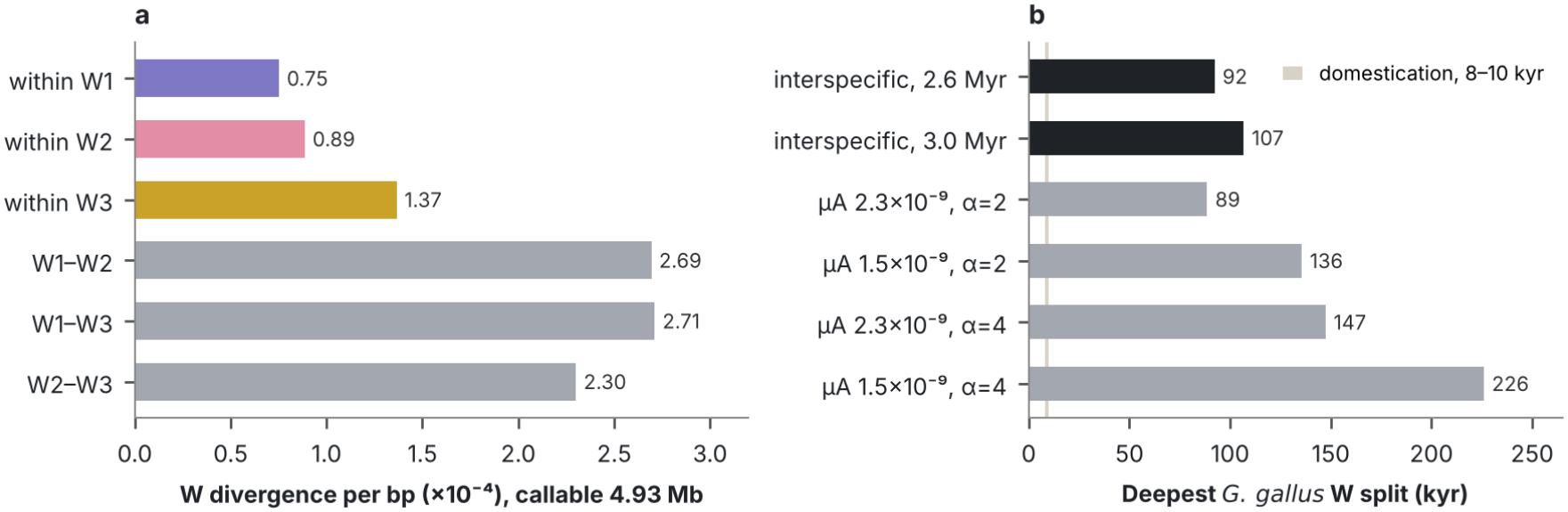
Age of the W lineages. **a**, Per-bp W divergence (×10^-4^) within and between lineages over the callable 4.93 Mb. **b**, Age of the deepest *G. gallus* W split under a 2.6- or 3.0-Myr *gallus*–*lafayettii* split, and under μW = 2μA/(1+α) with μA 1.5–2.3×10^-9^ per bp per year and α 2–4; the shaded line marks domestication (about 8–10 kyr; archaeological estimates are younger).

**Supplementary Fig. 2.**
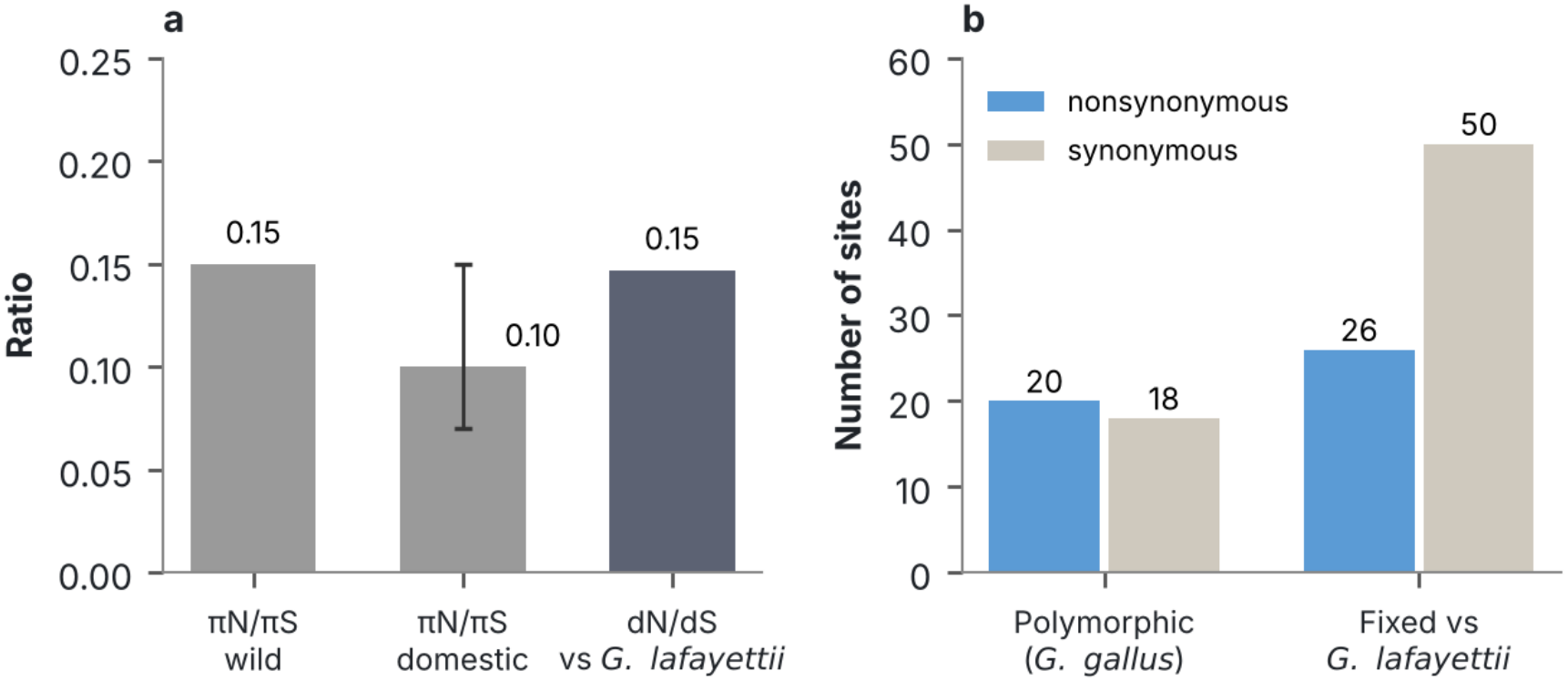
Selection on single-copy W genes. **a**, πN/πS in wild and domestic females (domestic, subsampling interval) and dN/dS against *G. lafayettii* for 26 single-copy W genes. **b**, McDonald–Kreitman counts of nonsynonymous and synonymous polymorphisms within *G. gallus* and fixed differences from *G. lafayettii* (NI 2.14, p=0.07).

**Supplementary Fig. 3.**
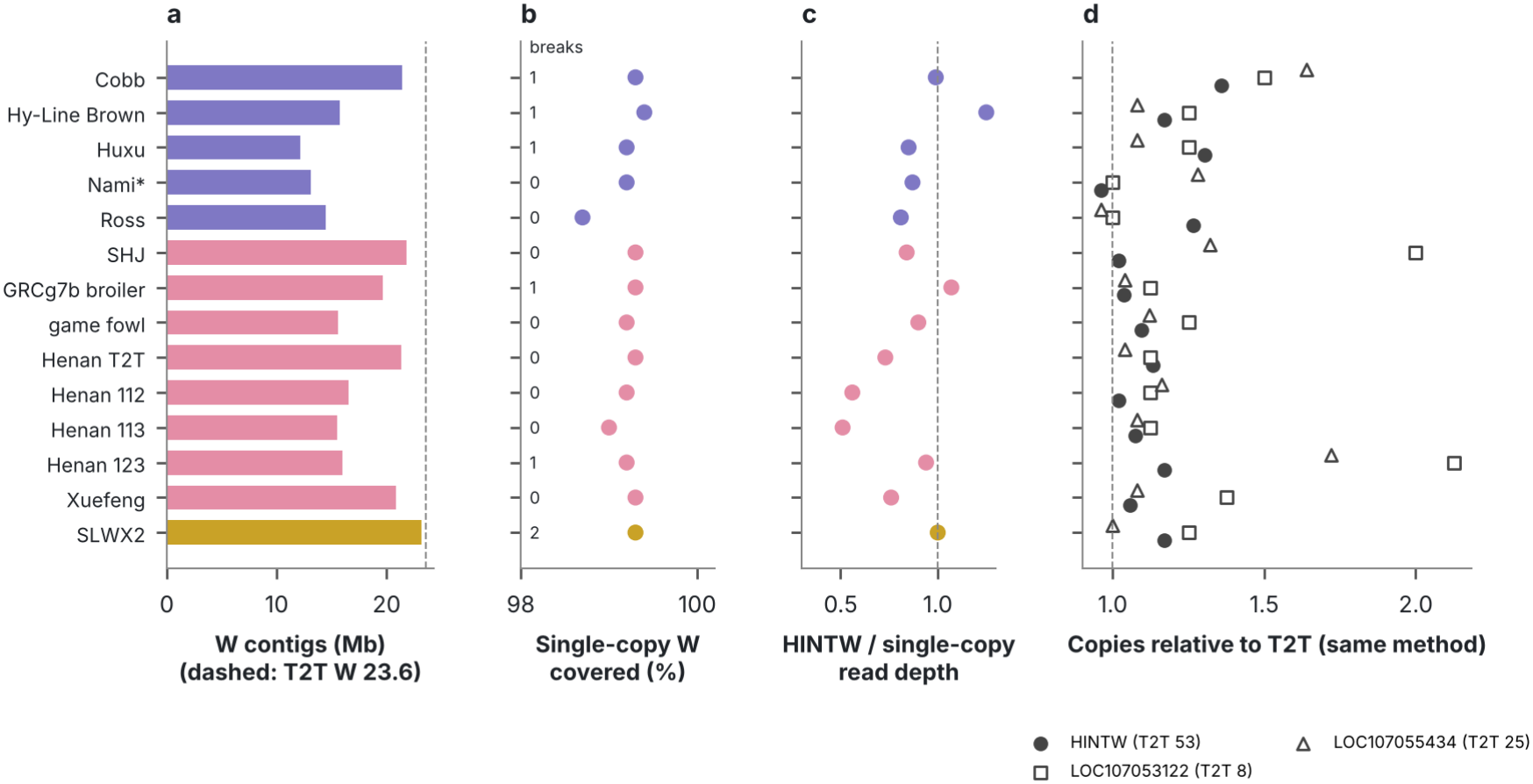
Whole-W assemblies of 14 HiFi females. **a**, Total W-contig length. **b**, Percentage of the callable single-copy W covered, with the number of candidate breakpoints inside single-copy W. **c**, HINTW/single-copy read depth on each bird’s own assembly; values of 0.5–0.6 in two Henan birds reflect library under-sampling of the array. **d**, Ampliconic family copies relative to the T2T, counted by the same method. HINTW agrees with the array assemblies within 1–2 units and five families are identical in all birds, whereas LOC107053122 and LOC107055434 counts are sensitive to assembly duplication.

**Supplementary Fig. 4.**
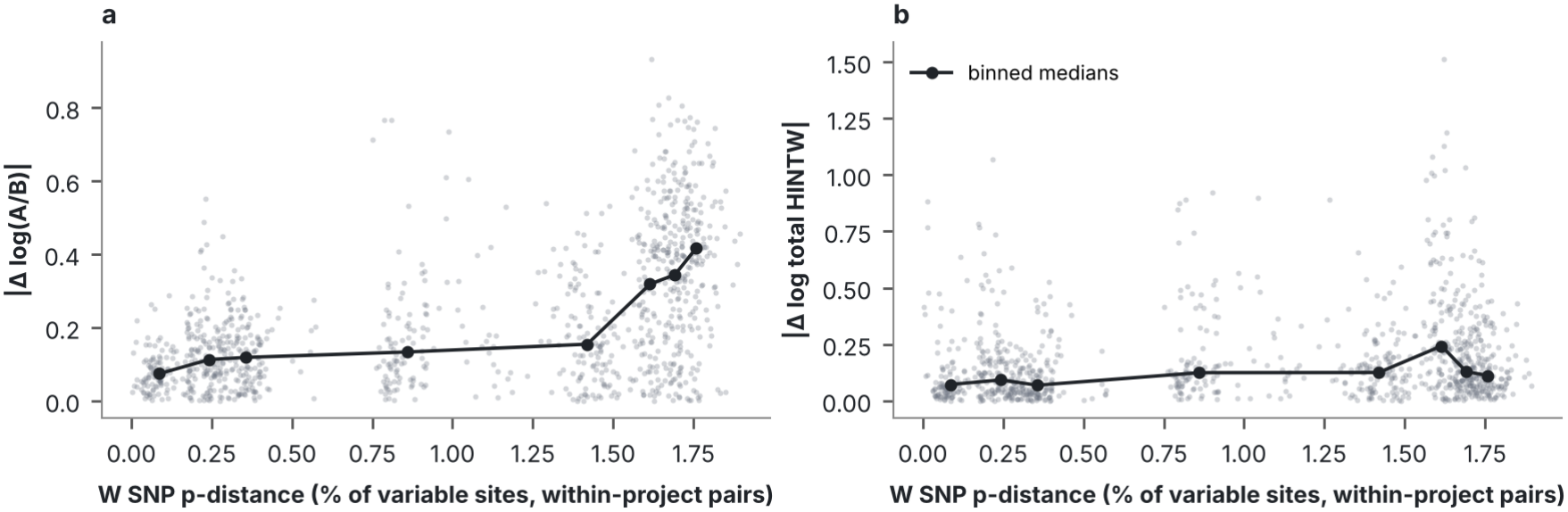
Within BioProjects, composition but not total size diverges with W distance. Pairs of females from the same BioProject against W p-distance (% of variable sites). **a**, |Δlog(A/B)| (B-deletion carriers excluded) rises with W divergence (ρ=0.50; within-project permutation p=0.002). **b**, |Δlog total HINTW| does not rise with W divergence; black points and lines give binned medians in both panels.

**Supplementary Fig. 5.**
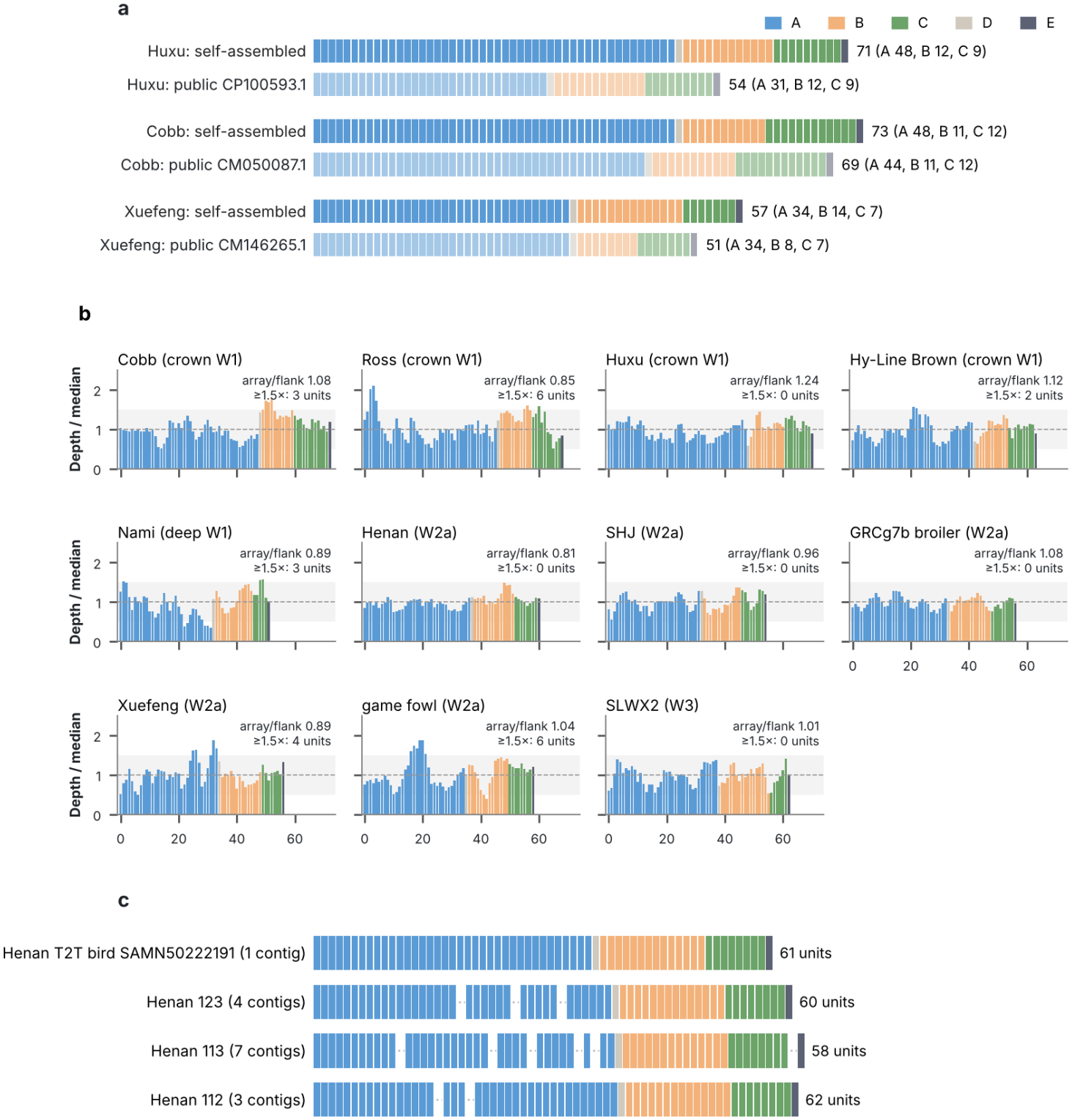
Assembly quality checks. **a**, Same-bird public versus self-assembled arrays for Huxu, Cobb and Xuefeng; the public arrays lack 4–17 units. **b**, Per-unit self-mapped read depth (unit interiors), normalised to the array median, along all 11 complete self-assembled arrays (bars coloured by subfamily; grey band, 0.5–1.5 times the median); each panel gives the array/flank depth and the number of units at ≥1.5× the median. When each such unit counts as two copies, crown-W1 A/B (3.4–4.0) still does not overlap the rest (2.2–2.9). **c**, One W2a haplotype (Henan) assembled in four HiFi birds; dotted lines mark contig breaks.

**Supplementary Fig. 6.**
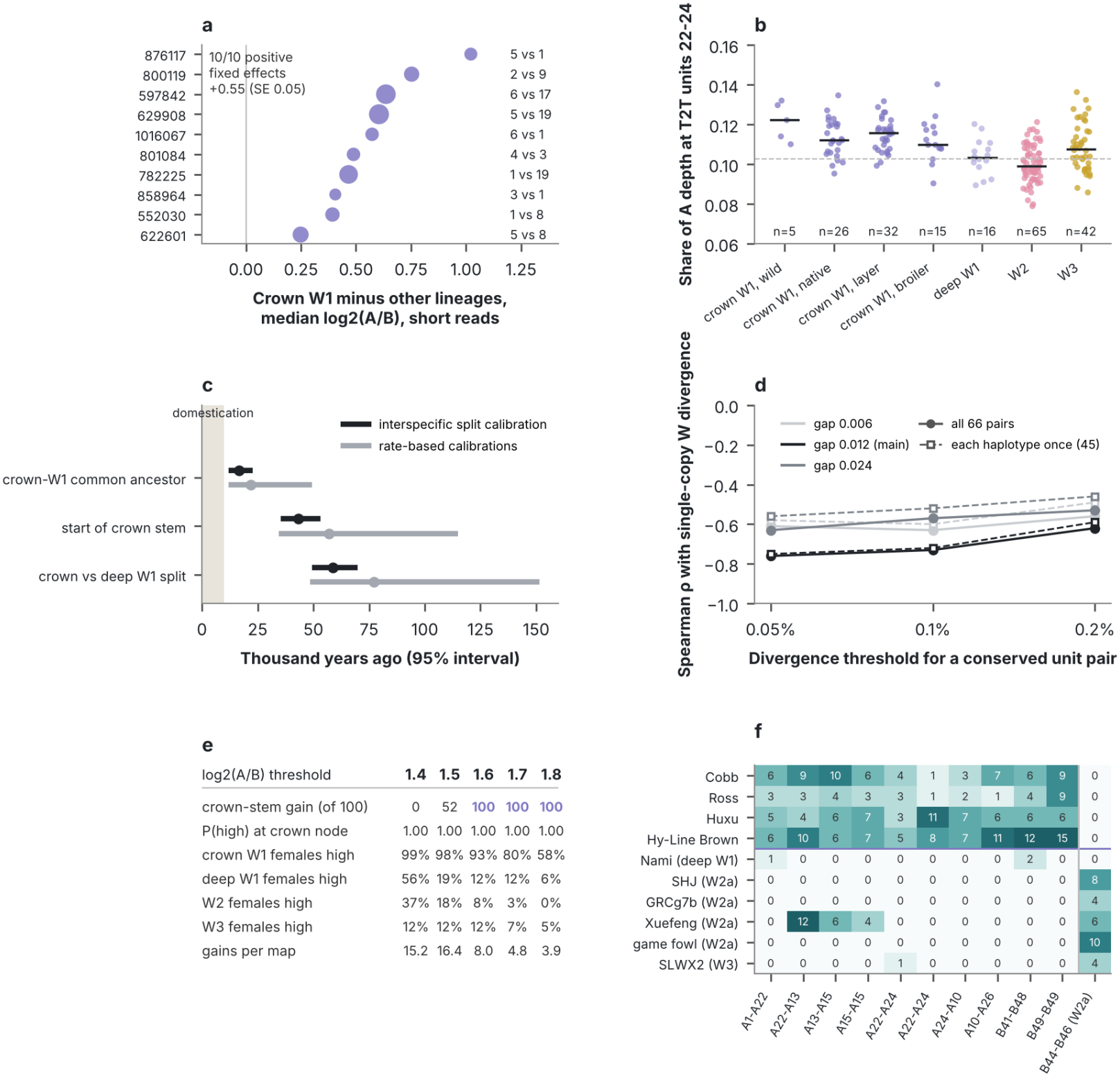
Robustness of the crown-W1 results. **a**, Difference in median log2(A/B) between crown-W1 females and females of other lineages within each of the ten BioProjects that contain both (short reads; point size, number of females; labels, crown versus other); BioProject fixed-effects model +0.55 (SE 0.05). **b**, Share of A-subfamily short-read depth at T2T units 22–24, the signature of the distal A expansion, by group (bars, medians; dashed line, median of non-crown females). **c**, Node ages for the crown-W1 clade from mean distances between the groups each node separates on the ML tree, with 95% intervals from a 100-kb block bootstrap combined with the calibration range, under the interspecific split calibration (black) and rate-based calibrations (grey); shading, domestication. **d**, Spearman ρ between unit-level sequence conservation and single-copy W divergence (Fig. 6e) for divergence thresholds of 0.05–0.2% and gap costs of 0.006–0.024, with all 66 array pairs (solid) or with same-haplotype arrays averaged (45 pairs, dashed); all Mantel p≤0.004. **e**, Stochastic character mapping of high versus low log2(A/B) at five thresholds (100 maps each): maps with a low-to-high transition on the crown-clade stem, posterior probability of the high state at the crown-clade node, share of females in the high state and gains per map. **f**, Raw HiFi reads of ten birds mapped without baiting to the complete Cobb and SHJ arrays: number of reads with ≥99.7% identity spanning each crown-W1-specific unit junction on the Cobb array (left) and the W2a-specific junction on the SHJ array (right) by ≥3 kb on both sides. Junction labels give the best-matching T2T unit types; two A22–A24 junctions occur in the Cobb array.

**Supplementary Fig. 7.**
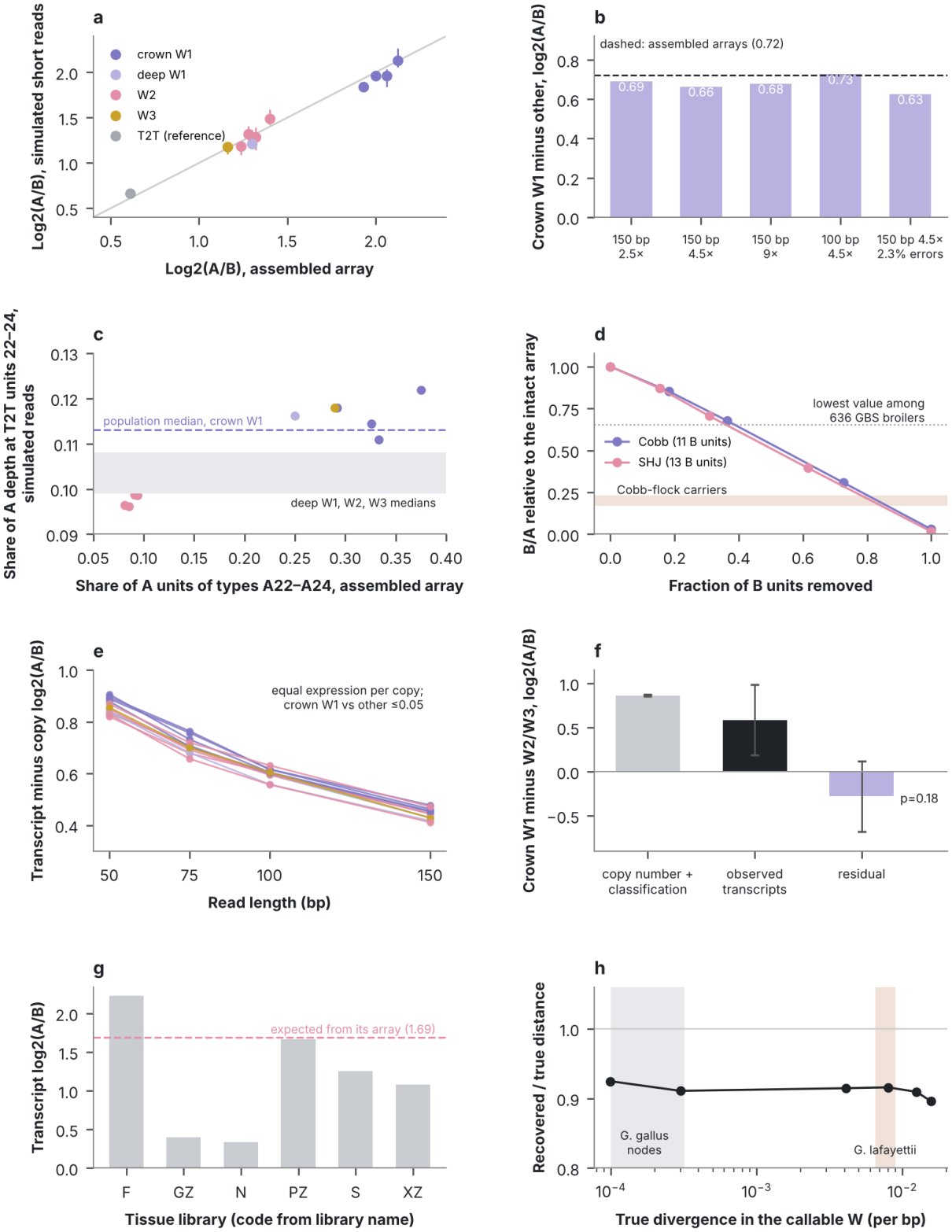
Simulation checks of short-read, transcript and distance estimates. **a**, log2(A/B) of simulated 150-bp, 4.5× libraries from the 12 complete arrays, processed with the population pipeline, against the assembled value (points, mean of three replicates; bars, range; bias −0.10 to +0.08). **b**, Crown-W1 minus other log2(A/B) in simulated libraries (each haplotype counted once) under each depth, read length and error setting; dashed line, assembled arrays. **c**, Share of A-subfamily depth at T2T units 22–24 in simulated libraries against the share of A units of types A22–A24 in the array; line and band, population medians of crown-W1 and other females. **d**, B/A relative to the intact array after removing B units from the Cobb and SHJ arrays; band, Cobb-flock carriers relative to non-carriers; dotted line, lowest within-batch value among 636 GBS broilers. **e**, Transcript minus copy log2(A/B) for transcripts simulated with equal expression per unit and classified as the RNA-seq data, by read length (one line per array; colour, lineage). **f**, Crown-W1 minus W2/W3 log2(A/B) in the 30 ovary and gonad libraries of four studies: expected from the arrays and classification, observed, and residual (BioProject fixed effects; bars, 95% intervals). **g**, Transcript log2(A/B) in six tissue libraries of the Xuefeng bird against the value expected from its own array (dashed); tissue codes come from library names, because the metadata do not name the tissues. **h**, Recovered relative to true divergence in simulated W genomes processed and jointly called as the population data; shading, ranges of the crown-W1 node distances and of the *G. lafayettii* calibration; node ages change by less than 2%, and on bins where *G. lafayettii* maps at normal depth they are 14, 41 and 55 kyr. Data in Supplementary Data 4.

**Supplementary Fig. 8.**
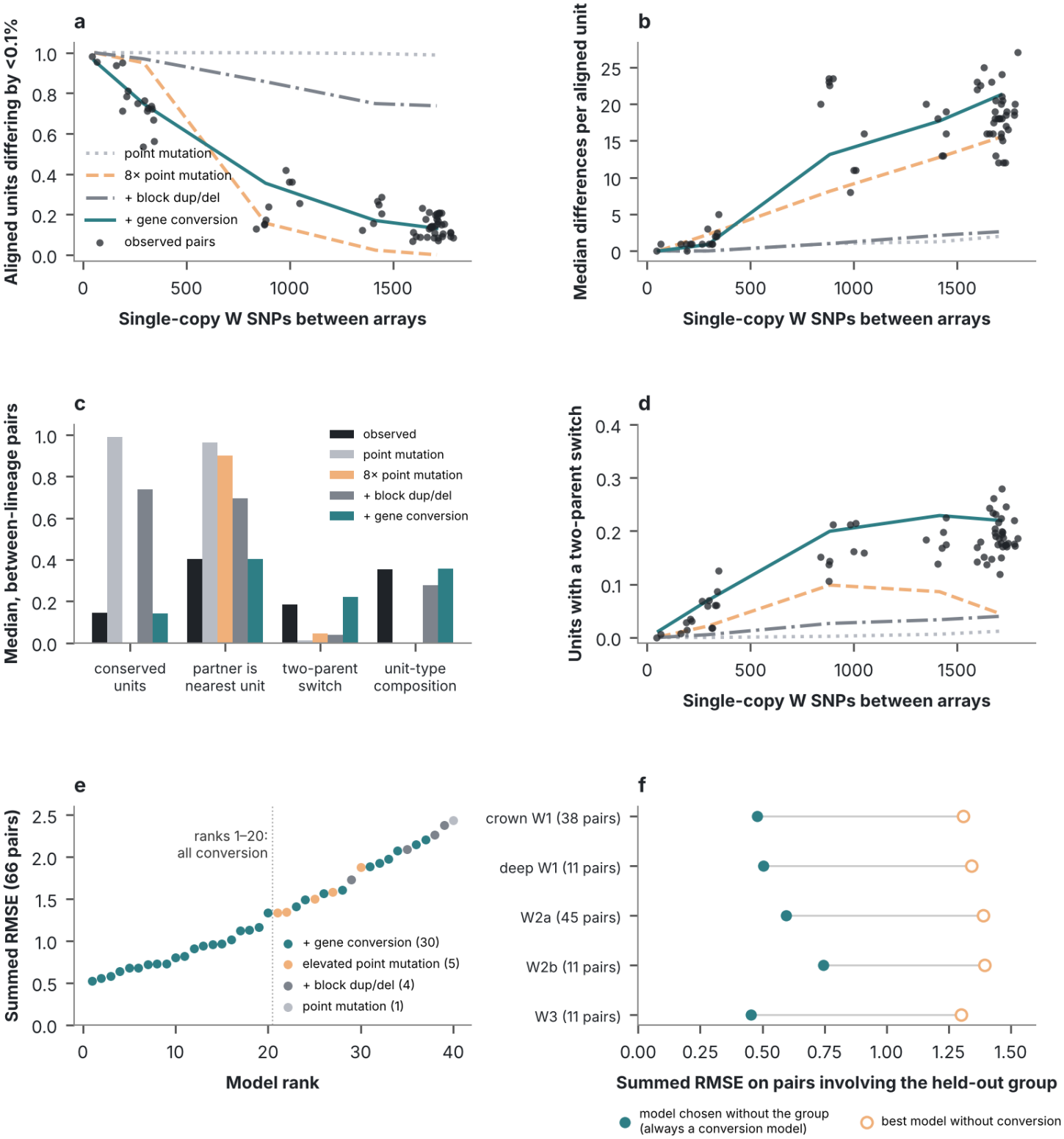
Null models for unit conservation. **a–d**, Forward simulations from each of the 66 array pairs: unit-level sequence conservation (**a**) and median differences between aligned units (**b**) against single-copy W divergence (points, observed pairs; lines, model medians in divergence bins), four statistics in between-lineage pairs (**c**) and the share of mosaic units (**d**), under point mutation at the single-copy rate, at eight times that rate, with block duplication and deletion, and with gene conversion added (2-kb tracts, 240 events per array per 3.5×10^-4^ pairwise divergence). **e**, All 40 models ranked by the summed RMSE over the 66 pairs (median differences divided by 20; the other statistics are proportions). The 20 best all include gene conversion; 11 conversion settings, mostly with few events (10–60 per array) or 0.5-kb tracts, fit no better than elevated point mutation. In 1,000 bootstraps over pairs, and in 1,000 over arrays, which keep pairs that share an array together, the best model always included conversion (RMSE gap to the best model without it 0.81, 95% interval 0.73–0.88, and 0.80, 0.66–0.90). **f**, Leave one haplotype group out: the model chosen on the remaining pairs, always a conversion model, scored on the pairs involving the held-out group, against the best model without conversion. Data in Supplementary Data 4.

**Supplementary Fig. 9.**
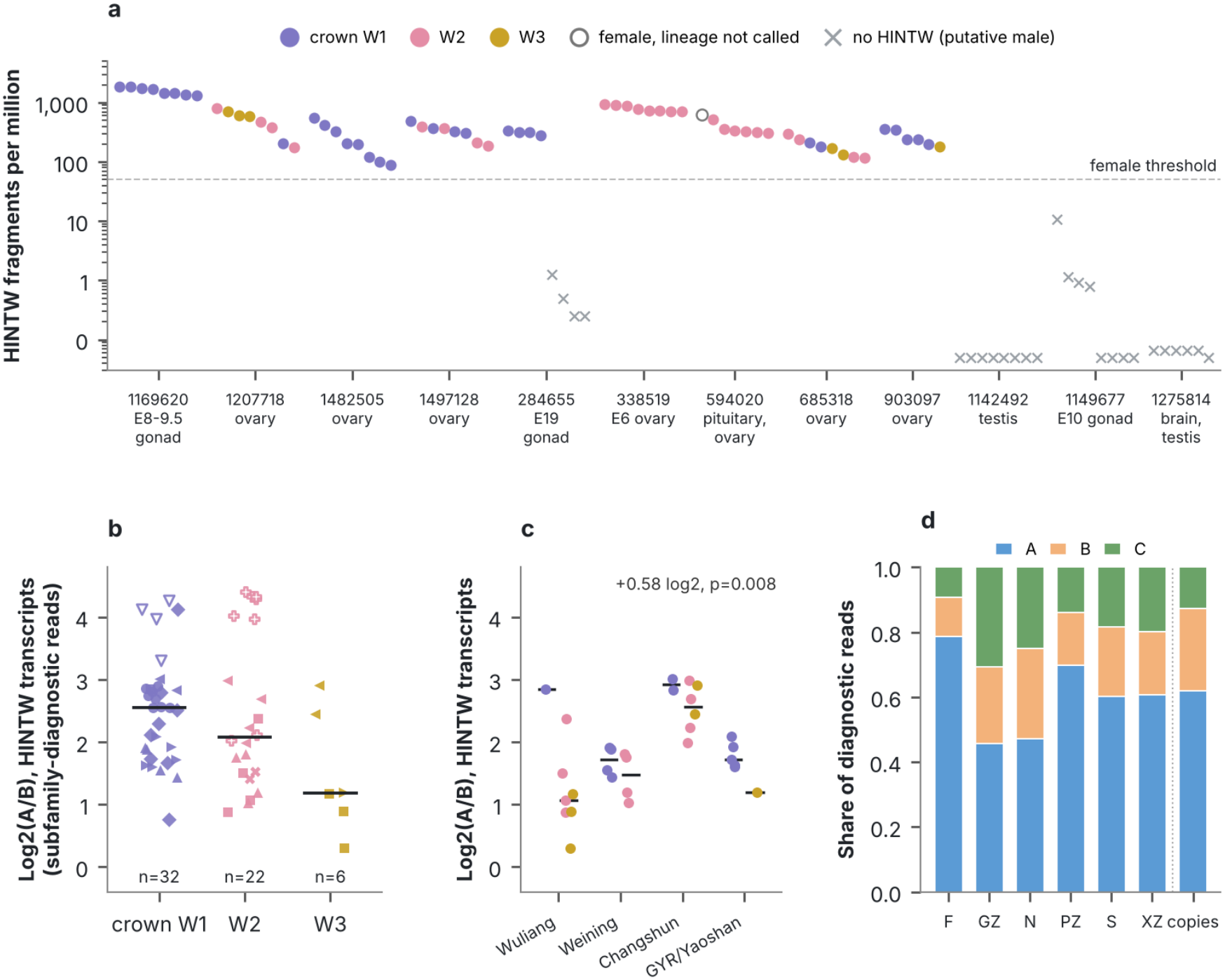
HINTW expression across W lineages. **a**, HINTW fragments per million in 91 public RNA-seq libraries from 12 BioProjects (one point per library; one run with a failed download is omitted). Colour, W lineage called from W SNPs in the transcripts; open circle, female library with too few W sites for a call; crosses, libraries without HINTW expression (putative male); dashed line, the threshold used to call females (50 per million). **b**, log2(A/B) of subfamily-diagnostic HINTW reads in 60 ovary and gonad libraries by W lineage (shape, BioProject; open symbols, 50-bp reads; bars, medians). **c**, Crown-W1 versus W2 and W3 females in the four ovary studies that contain both (bars, medians): crown-W1 libraries are higher by 0.58 log2 units (linear model with BioProject fixed effects, p=0.008; within-project permutation p=0.001). **d**, Subfamily share of diagnostic HINTW reads in six tissue libraries of the Xuefeng bird (W2a; the seventh library has no HINTW reads) and its array copy share (tissue codes from library names).

## Supplementary Information

| Item | Content | File |
|---|---|---|
| Supplementary Fig. 1 | Age of the W lineages under alternative calibrations | Supplementary_Figures/Supplementary_Fig1.pdf |
| Supplementary Fig. 2 | Selection on 26 single-copy W genes: πN/πS, dN/dS and McDonald–Kreitman counts (NI 2.14, p=0.07) | Supplementary_Figures/Supplementary_Fig2.pdf |
| Supplementary Fig. 3 | Fourteen whole-W assemblies: W contig length, single-copy coverage and breakpoints, HINTW/single-copy depth, ampliconic copies relative to the T2T | Supplementary_Figures/Supplementary_Fig3.pdf |
| Supplementary Fig. 4 | Within BioProjects, composition but not total size diverges with W distance | Supplementary_Figures/Supplementary_Fig4.pdf |
| Supplementary Fig. 5 | Assembly QC: same-bird public versus self-assembled arrays, per-unit self-depth along all 11 complete arrays, the Henan haplotype in four birds | Supplementary_Figures/Supplementary_Fig5.pdf |
| Supplementary Fig. 6 | Robustness: within-BioProject crown-W1 effects, distal A signature by group, node ages, Fig. 6e sensitivity, ancestral-state threshold sensitivity, raw-read junction support | Supplementary_Figures/Supplementary_Fig6.pdf |
| Supplementary Fig. 7 | Simulation checks: short-read copy ratios, lineage difference, distal A share and B loss; transcript classification bias, observed versus expected transcript contrast and Xuefeng tissues; reference bias in W distances | Supplementary_Figures/Supplementary_Fig7.pdf |
| Supplementary Fig. 8 | Forward null models for unit conservation and robustness of the model ranking | Supplementary_Figures/Supplementary_Fig8.pdf |
| Supplementary Fig. 9 | HINTW expression and transcript subfamily composition across W lineages in 91 public RNA-seq libraries, and in six tissues of the Xuefeng bird | Supplementary_Figures/Supplementary_Fig9.pdf |
| Supplementary Data 1 | Females analysed: short-read females (accessions, species, group, lineage, QC, copy numbers), long-read females, the B-deletion screen and RNA-seq libraries | Supplementary_Data/Supplementary_Data_1.xlsx |
| Supplementary Data 2 | Complete array assemblies (subfamily counts, self-depth checks and collapse correction), unit annotation and whole-W assembly statistics | Supplementary_Data/Supplementary_Data_2.xlsx |
| Supplementary Data 3 | Pairwise single-copy W distances and unit-level sequence conservation for 66 array pairs | Supplementary_Data/Supplementary_Data_3.xlsx |
| Supplementary Data 4 | Simulated short-read libraries and population bias correction, competitive junction support, forward null models, transcript classification simulation, simulated reference bias in W distances, decomposition of the absolute copy-number bias and robustness of the null-model ranking | Supplementary_Data/Supplementary_Data_4.xlsx |

